# Prematurity, Ventilation, and Recovery: Fetal Lung Epithelial Cell Monolayer Dysfunction Caused by Positive Pressure Gradients

**DOI:** 10.64898/2026.12.07.771881

**Authors:** Jonas Naumann, Daniela Ulrich, Tabea Peukert, Ulrich H. Thome, Mareike Zink, Mandy Laube

## Abstract

**Background:** Respiratory distress syndrome, often necessitating mechanical ventilation (MV), and resulting in bronchopulmonary dysplasia, remains a significant challenge in neonatology. The fundamental mechanisms underlying associated valo-, baro-, and atelectrauma in the preterm lung have yet to be identified. This study investigated the specific impact of positive pressure in ventilator-induced lung injury, recognizing that positive pressure fundamentally differs from negative pressure of physiological breathing.

**Methods:** A custom-built pressure chamber was used to decouple pressure from mechanical strain, enabling analysis of various physiological factors on fetal distal lung epithelial (FDLE) cell monolayers during positive pressure gradient application. Experimental variables included pressure levels (4, 8, or 20 cmH_2_O), oxygen levels (21 % vs. 60 %), presence of surfactant, and culture conditions (medium submerged (MED) vs. air-liquid interface (ALI)). Epithelial integrity was assessed in electrophysiological experiments and a FITC-dextran permeability assay, while plasma membrane integrity was evaluated through luminescence-based detection of intracellular proteases release following pressure application. The experimental design incorporated a 24-hour recovery phase following pressure exposure to assess epithelial injury and recovery in FDLE cell monolayers.

**Results:** Prolonged exposure to positive pressure impaired integrity at both the epithelial and plasma membrane levels. Moderate pressure gradients (4–8 cmH_2_O) caused initial impairment, whereas higher pressures (20 cmH_2_O) led to more pronounced dysfunction. The release of intracellular proteases was less evident in MED conditions than in ALI culture conditions. Under normoxic conditions, surfactant application partially preserved plasma membrane integrity. Conversely, epithelial and cellular injury tended to be reduced under hyperoxic conditions, unless surfactant was present. The 24-hour recovery period following pressure application resulted in enhanced epithelial and plasma membrane integrity, partially surpassing baseline levels.

**Discussion:** The results challenge the notion of a primarily cytotoxic mechanism and instead support a mechanically induced epithelial injury that is at least partially reversible. Further, positive pressure was found to impair ENaC-mediated Na^+^ transport, potentially impacting alveolar fluid clearance in the already compromised preterm lung. Collectively, these findings offer new insights into the mechanisms by which purely positive pressure induces fetal epithelial damage and inform future research on ventilation-induced lung injury.

**Graphical Abstract:** 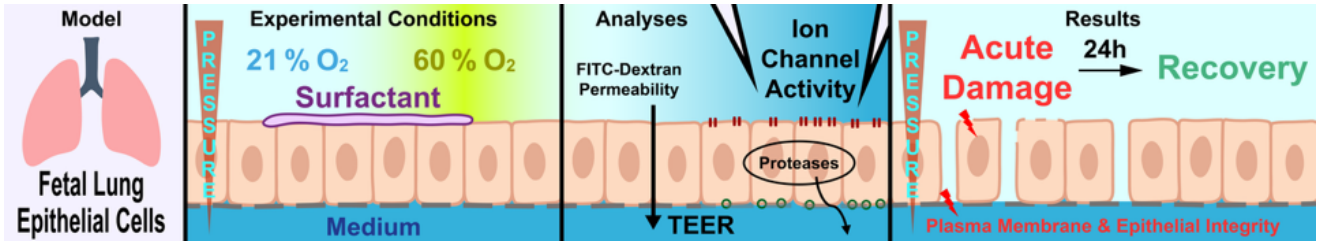

Pressure gradients affecting primary fetal distal lung epithelial cells under various conditions impact the integrity of both the monolayer and individual cells. A regeneration period following pressure application resulted in complete or improved recovery from the acute damage.

## 1. Background

Preterm birth is a leading cause of neonatal morbidity and mortality, affecting 11 % of newborns globally, and poses a serious public health concern.(1) Prematurity is defined as the delivery of a newborn before 37 weeks of gestation, which can lead to a variety of complications. One major challenge associated with prematurity is the respiratory distress syndrome (RDS), which is linked to the immaturity of the newborn’s lungs and surfactant deficiency. This results in alveolar collapse and impaired alveolar fluid clearance (AFC).(2,3) Clinically, preterm infants frequently require mechanical ventilation (MV) as a lifesaving intervention to ensure gas exchange. However, MV is a primary risk factor for the development of bronchopulmonary dysplasia (BPD),(4) a chronic lung disease characterized by inflammation and impaired alveolarization.(5) Prematurity is thus associated with both acute respiratory morbidities, particularly RDS, and an increased risk of such chronic lung disease, most notably BPD. It remains unclear how MV – often associated with volutrauma (overdistention from lung inflation), barotrauma (damage from high pressures), or atelectrauma (repetitive alveolar collapse and reopening) – specifically affects the immature lung.(6)

Despite advances in clinical practice and the introduction of more lenient ventilation modes, the incidence of BPD in extremely preterm infants has not decreased significantly over the past two decades.(7) This discrepancy underscores a critical gap in our understanding of the biomechanical and cellular mechanisms by which ventilation therapies can save preterm lives but simultaneously damage the immature lung. Mechanically, MV generates a positive pressure gradient across the pulmonary tissue, which differs significantly from the physiological mechanisms of spontaneous breathing.(8) The forces exerted across the epithelial cells in the lungs of premature infants may induce subtle yet cumulative effects on epithelial cell polarity, membrane tension, and paracellular barrier function.

Another critical dimension of neonatal respiratory treatment is the use of elevated fractional inspired oxygen (FiO2) to ensure adequate oxygen saturation (SpO2). Although oxygen supplementation is indispensable in neonatal intensive care, the immature antioxidant defenses of preterm lungs render them particularly susceptible to hyperoxia.(9,10) Balancing the prevention of hypoxia with the avoidance of hyperoxia remains a major challenge in clinical settings since excessive oxygen exposure can increase the risk of chronic lung injuries, such as BPD.(10)

From a translational perspective, alveolar type II (AT2) cells are well-suited for studying the influence of hydrostatic forces and hyperoxia on preterm alveolar epithelial cells. These cells are crucial to the alveolar lung epithelium,(11) as they produce surfactant, which is essential for reducing surface tension and preventing alveolar collapse.(12) Furthermore, in terms of AT2 cell polarization, ion channels such as the apical epithelial sodium channel (ENaC) and the basolateral Na,K-ATPase mediate transepithelial Na^+^ transport and fluid absorption,(13) essential for AFC and gas exchange. Additionally, AT2 cells play a critical role in repairing the epithelium following injury, acting as progenitors of AT1 cells.(11,14) Accordingly, the impact of forces resulting from hydrostatic pressure variations and hyperoxia on AT2 cells may have significant implications for epithelial regeneration and, ultimately, long-term lung development.

Notably, preterm lungs have demonstrated repair capabilities in the absence of MV.(15) Moreover, experimental data suggest that a subset of AT2 cells can proliferate and subsequently differentiate, restoring alveolar barrier function following injury.(16) However, a critical gap in translational research exists regarding the capacity for epithelial recovery in immature lungs when subjected to hydrostatic forces from positive pressure MV alongside high oxygen exposure.

The specific effects of positive pressure in the absence of significant mechanical strain, have not been thoroughly investigated in immature lungs*. In vivo* models struggle to separate the effects of positive pressure from global mechanical deformation, limiting our understanding of underlying mechanisms. Consequently, a controlled *in vitro* approach is necessary to directly probe the effects of sustained positive pressure gradients on epithelial cells at the microscopic scale. To address this gap, we developed a pressure-controlled *in vitro* model system, featuring a custom-designed pressure chamber where primary fetal distal lung epithelial (FDLE) cells are exposed to defined pressure levels. This design separates the effects of positive pressure from mechanical strain, offering a novel insight into how barometric conditions may influence cellular physiology during MV. The FDLE cells are derived from rat fetuses in the saccular stage of lung development, corresponding to 24-36 weeks of human gestation, the period when human preterm infants are most susceptible to ventilation-induced lung injury (VILI).(17) Thus, a confluent, polarized epithelial monolayer of AT2 cells can be subjected to clinically relevant conditions, allowing for direct assessment of pressure-dependent changes in epithelial function, integrity, and surfactant dynamics. Concurrently, elevated oxygen levels (∼60 %) may be utilized to evaluate pressure- and oxygen-mediated effects on epithelial integrity and ion channel activity.

By integrating this mechanistic cell-based model with the clinical implications of VILI in preterm infants, we can gain further insights into how MV-driven positive pressure gradients and hyperoxia modulate epithelial injury and the repair of fetal lung epithelial cells. As a result, there is promising potential for discovering innovative pathways to reduce pressure-induced lung injury and improve respiratory outcomes in preterm infants.

## 2. Materials and Methods

### 2.1. Fetal Distal Lung Epithelial Cell Isolation and Culture

FDLE cells, a model for AT2 cells, were isolated as previously described.(18) All experimental protocols were approved by the institutional review board (IRB: Landesdirektion Leipzig, Leipzig, Germany, permit number: TVV15/22) and conducted in accordance with Directive 2010/63/EU. In essence, Sprague Dawley rats were obtained from either the medical experimental center at Leipzig University or Janvier (Janvier-Labs, France). Pregnant rats were maintained at a constant temperature (22°C) and humidity (55%), under a 12-hour day/night cycle. Food and water were provided *ad libitum*. On gestational day E20.5 (term: E22), pregnant rats were euthanized using pentobarbital. In each preparation, FDLE cells were isolated from the pooled lungs of approximately 30 fetuses from two pregnant rats. After mincing the fetal lungs mechanically, the resulting cell suspension was enzymatically digested in Hanks Balanced Salt Solution (HBSS, 14170138, Thermo Fisher Scientific, MA) containing 0.125 % trypsin (15090046, Thermo Fisher Scientific) and 0.4 mg⋅ml^-1^ DNAse (LS006333, CellSystems, Germany) for 10 minutes at 37 °C. Subsequently, a second digestion in HBSS containing 0.1 % collagenase (LS004196, CellSystems) and 0.4 mg⋅ml^-1^ DNAse was done for 15 minutes at 37 °C. To terminate the digestions, minimum essential medium (MEM, 21090055, Thermo Fisher Scientific) with 10 % fetal bovine serum (FBS, S0615, Sigma-Aldrich, MO) was used. FDLE cells were finally plated twice for 1.5 hours to remove adjacent lung fibroblasts, followed by differential centrifugation. The cell suspension contained FDLE cells with >95% purity.(19,20) Cell culture medium was composed of MEM with 10 % FBS, 100 U⋅ml^-1^ penicillin (P0781, Sigma-Aldrich), 100 μg⋅ml^-1^ streptomycin (P0781, Sigma-Aldrich), 25 μg⋅ml^-1^ amphotericin B (A4888, Sigma-Aldrich), and 2 mM L-glutamine (G7513, Sigma-Aldrich). Medium was changed daily. FDLE cells were cultured submerged with media at 37 °C, with 5 % CO₂ and 21 % O₂, in a relative humidity of 100 %. Notably,

FDLE cells were cultured on permeable membrane inserts, which leads to their polarization, resulting in the formation of an apical and a basolateral cell compartment. With respect to the physiological characteristics of the lung epithelium, the apical side faces the alveolar lumen, while the basolateral side faces the interstitium. In the experimental setup, the apical side faced the well’s top. FDLE cells were seeded either on Snapwell inserts (1.1 cm^2^, 3407, Corning, NY) at a density of 10^6^ cells per insert for Ussing chamber analysis or on Thincert inserts (4.6 cm^2^, 657641, Greiner Bio-One, Germany) at a density of 2⋅10^6^ cells per insert for the plasma membrane integrity assay. FDLE cells were subjected to the experimental conditions detailed below, 72-96 hours after seeding.

### 2.2. Description of Experimental Groups

FDLE cells were subjected to controlled transepithelial pressure gradients of 4, 8 cmH_2_O, and 20 cmH_2_O, respectively. During pressure application, cells were incubated at 37 °C. The selection of the applied pressures was based on different ventilation scenarios. In general, MV of preterm infants can be categorized into noninvasive ventilation modes, such as continuous positive airway pressure (CPAP), which uses pressures of 4–8 cmH_2_O,(21,22) and invasive ventilation modalities, with pressures of approximately 20 cmH_2_O.(21) Pressure exposure lasted either 1 hour or 4 hours, depending on the experiment.

During most pressure applications (see Table 1), the apical medium was removed to establish an air-liquid interface (ALI); in a subset of experiments, apical medium remained in place during pressure application (MED). The distinction between MED and ALI was implemented to simulate the physiological situation in which fetal pulmonary fluid is still present in the lungs during MV or has already been absorbed. Moreover, an additional set of experiments included a preconditioned ALI group, in which cells were maintained under ALI conditions for several hours or days before pressure exposure.

**Table 1:** Overview of the experimental groups.

| **Group type** | **Pressure gradient** | **Duration** | **Apical condition** | **O<sub>2</sub> level** | **Extras** |
|---|---|---|---|---|---|
| *ACUTE RESPONSE* |  |  |  |  |  |
| Acute–MED | 4 / 8 / 20 cmH<sub>2</sub>O | 1 h / 4 h | Medium present | 21 % | – |
| Acute–ALI | 4 / 8 / 20 cmH<sub>2</sub>O | 1 h / 4 h | Medium removed (ALI) | 21 % or 60 % | – |
| Acute–ALI + Surfactant | 20 cmH<sub>2</sub>O | 1 h / 4 h | ALI | 21 % or 60 % | surfactant apically |
| Acute–ALI pre-conditioned | 4 / 8 / 20 cmH<sub>2</sub>O | 1 h / 4 h | ALI (established hours–days before pressure exposition) | 21 % or 60 % | pre-ALI culture before pressure application |
| *RECOVERY (24 h post-pressure application)* |  |  |  |  |  |
| REC | 4 / 8 / 20 cmH<sub>2</sub>O | 1 h / 4 h | ALI during pressure application | 21 % or 60 % | 24 h recovery with apical medium |

Cells were simultaneously exposed to 21 % O2 (normoxia) or 60 % O2 (hyperoxia). Exposure to 21 % O₂ approximates the physiological O2 tension that fetal lung cells experience after birth and serves as a normoxic reference condition. In contrast, the selection of 60 % O₂ represents a clinically relevant hyperoxic level, further supported by the ILCOR consensus on neonatal life support, which recommends initial oxygen levels of 21–30 % for the respiratory support of preterm infants, rather than 60–100 %.(23) In selected acute-response measurements, detailed below, surfactant was applied to the apical surface immediately before pressure application to assess the role of surfactant in MV in the context of O2-induced inflammation and monolayer dysfunction.

Two experimental timelines were used. In the acute-response scheme, cells were analyzed immediately after pressure and O2 exposure. Acute samples included groups maintained under MED, ALI, ALI with apical surfactant, and the preconditioned ALI condition. In the recovery scheme (REC), cells exposed to pressure under ALI conditions were returned to standard culture conditions for 24 h, with apical medium added back after pressure application.

Not all analytical methods were applied to all combinations of O2, MED, surfactant, or ALI-preconditioning. The specific combinations of experimental groups and assays are detailed in the corresponding results section. In all figures, gray and turquoise indicate acute-response experiments, while brown and red indicate the corresponding recovery experiments. Gray and brown denote 1-hour, turquoise and red 4-hour pressure application. Dark shading represents 21 % O2, light shading 60 % O2, and hatching the apical application of surfactant.

### 2.3. Pressure Chamber

To simulate the hydrostatic overpressure experienced by the preterm lung during MV, a self-built pressure chamber was designed and constructed (see Supporting Information Figure S1). This approach is founded on the description provided by Ressler et al.(24) The design is straightforward and can be readily elucidated. Each cell culture insert functions as an individual pressure chamber. Depending on the insert size, a suitable rubber plug (11 mm or 22 mm, HW-0311, HeyWin, China) was prepared for airtight placement on the insert. Two cannulas, either 0.90 x 40 mm (4657519, B. Braun SE, Germany) for the larger inserts or 1.10 x 33 mm (4268113S-01, B. Braun SE) for the smaller inserts, were inserted through these plugs to establish inflow and outflow for gassing. A hose system composed of silicone hoses functions as a conduit for gas transportation. Several wells or well plates were connected either in series or in parallel tubing. An individual gas mixture was used as the inflow for the gassing process, while a U-tube with an adjustable water column served as the outflow. The gas mixture was humidified, and the flow rate was kept low, such that the gas was exchanged slowly and continuously throughout the exposure. Pressures of up to 35 cmH_2_O could be applied, with uniform gassing of the cells and gas outflow via the U-tube.

The pressure chamber creates a pressure gradient that acts on the cell monolayer from the apical to the basolateral side. This replicates the positive pressure and pressure gradient that acts on the epithelial cells in the lungs during MV. The gradient is caused by a pressure difference: the external air pressure and the overpressure of the water column act on the apical side of the monolayer, while only the external air pressure acts from the basolateral side. The insert membrane is permeable and devoid of any coating.

### 2.4. Surfactant Preparation

Calculating surfactant application and preparation is vital to achieve concentrations similar to those in preterm lungs, enabling effective observation of surfactant interactions under elevated O2 levels or pressure. Due to the unique challenges of prematurity, the following assessment serves as an educated estimate. Curosurf 120 mg (80 mg⋅ml^-1^, Chiesi, Germany), extracted from porcine lungs,(25) is used for treating neonates with RDS.(25) Dosage calculations rely on the mean birth weight of preterm infants with RDS, as this provides a crucial reference point for estimating lung surface area. Referring to a multicenter cohort study by Lamboley-Gilmert et al.,(26) a mean birthweight of 1,200 g has been assumed for very preterm infants with RDS. Further, a current guideline (September 2025) recommends poractant alfa doses of 100–200 mg/kg for RDS treatment in preterm infants.(27) Studies by Williams et al.,(28) and Dassios et al.,(29,30) were used to estimate the alveolar surface area for 1,200 g preterm infants at approximately 0.075 m^2^, indicating a need for 14 µl of surfactant per insert. To ensure optimal wetting of the entire membrane surface, a volume of 50 µl is recommended. To this end, 1.5 ml of Curosurf was diluted with 3.86 ml of phosphate-buffered saline (PBS) to yield a surfactant solution of 22.39 mg⋅ml^-1^ from which 50 µl was used per insert.

### 2.5. Plasma Membrane Integrity and Dysfunction

Plasma membrane integrity and dysfunction was analyzed using the CytoTox-Glo Cytotoxicity Assay (G9292, Promega, WI) according to the manufacturer’s instructions with minor adaptations to our culture format. Notably, this assay shows a direct correlation between plasma membrane integrity and luminescence signal strength, *viz.* plasma membrane integrity decreases as luminescence signal increases. For measurements, 350 µl of CytoTox-Glo (AAF-Glo Substrate, G607A, Promega) was added to the medium (500 µl) of each insert in the 6-well plates (657641, Greiner Bio-One), mixed briefly at 807 cpm, and incubated at room temperature for 15 minutes to allow cleavage of the substrate by “dead-cell” proteases. Initially, the well plates were tempered at room temperature to obtain a background luminescence measurement. Luminescence was measured using the Synergy H1 Microplate Reader (Agilent Technologies, Santa Clara, CA) to obtain the “non-viable” cell signal. To determine total protease activity (total cell number), digitonin (G944A, Promega) diluted in assay buffer (G146A, Promega) was added (33 µl in 5 ml). After an additional 15 minutes of incubation, luminescence was measured again. According to the manufacturer, viability and cytotoxicity metrics are calculated by subtracting the initial “dead-cell” signal from the post-lysis “total protease” signal, yielding the live-cell component. However, our experimental setup, featuring a filter separating two medium reservoirs, and the experimentally induced cell damage, which compromised epithelial integrity and caused leakage of apical medium, prevented us from proceeding with the intended calculation. Consequently, the initial luminescence signal from the impaired cells was the only usable data. While this signal is not highly informative on its own, it becomes meaningful when interpreted in comparison to the other experimental groups, since equal cell numbers were used during pressure application. The signal acquisition parameters included a gain of 150, a readout height of 1 mm, and an integration time of 1 s. The BioTek Gen5 software (Agilent Technologies) was used to record the data.

### 2.6. Ussing Chamber

Electrophysiological Ussing chamber analysis was performed as described before.(31) In brief, Ringer’s solutions with the following composition were utilized: 145 mM Na^+^, 5 mM K^+^, 1.2 mM Ca^2+^, 1.2 mM Mg^2+^, 125 mM Cl^-^, 25 mM HCO3^-^, 3.3 mM H2PO4^-^, and 0.8 mM HPO4^2-^ (pH 7.4). The apical solution was prepared using 10 mM mannitol, while the basolateral solution contained 10 mM glucose. The solutions were maintained at 37 °C during measurements and gassed with carbogen (5 % CO2 and 95 % O2). To assess the activity of the ENaC, a transepithelial current clamp (VCC MC8, Physiologic Instruments, FL) was used. The transepithelial potential (*V*te) and the transepithelial electrical resistance (TEER) were measured at 20-second intervals. After the *V*te reached a stable plateau, 10 μM amiloride (A7410, Sigma-Aldrich) was added to the apical side. Consequently, the amiloride-sensitive change in transepithelial potential (Δ*V*amil) was calculated to determine the activity of the ENaC. Only monolayers with TEER values exceeding 250 Ω⋅cm^2^ were classified as fully tight.(32) Amiloride was dissolved in water.

### 2.7. FITC-Dextran Assay

To evaluate transepithelial permeability, a fluorescein isothiocyanate (FITC)-dextran assay was performed. Under normal physiological conditions, FITC-dextran (2.5 mg⋅ml^-1^, 4 kDa, 46944, Sigma-Aldrich) cannot cross through an intact epithelial barrier. Changes in transepithelial integrity, including those induced by tight junction disruption under pressure and by varying O2 concentrations, were assessed. FITC-dextran was diluted 1:10 in phenolred-free cell culture medium (51200087, Thermo Fisher Scientific). After pressure and O2 application, diluted FITC-dextran (500 µl) was applied apically, while the basolateral compartment received 2 ml of medium without FITC-dextran. Subsequently, the plate was incubated at 37 °C under 21 % O2 for 24 hours. Thereafter, 100 μl of the medium from the basolateral compartment was transferred to a 96-well plate (655076, Greiner Bio One). Using the ClarioStar plate reader (BMG Labtech, Germany), the fluorescence signal from FITC-dextran was measured at excitation and emission wavelengths of 485 nm and 528 nm, respectively. The ClarioStar was operated with a focal height of 5.8 mm, a setting time of 0.4 s, and a gain of 750.

### 2.8. Statistics

In total, 32 rat preparations were performed. Consequently, we conducted 395 individual electrophysiological experiments, investigated 163 FDLE cell monolayers with FITC-dextran, and analyzed 406 FDLE cell monolayers for plasma membrane dysfunction. Each monolayer was cultured on a separate insert, constituting one independent observation and, at the same time, one experimental replicate. The sample size, n, reported throughout the manuscript and in the supplementary tables therefore refers to the number of measured monolayers. For the plasma membrane analysis, luminescence was measured at 21 positions per well, arranged in a 5 x 5 grid with the four corner positions omitted. The values of the inner 3 x 3 grid were averaged to obtain a single representative value for each well. A detailed list of sample sizes (n) for each experimental group and analysis method is provided in Supporting Information Table S1. Only one rat preparation across all experiments was identified as an outlier and excluded from the analysis. This occurred under MED conditions with 1-hour pressure application of 20 cmH_2_O. For transparency, Supporting Information Figure S2 provides a comparison of the results with and without inclusion of this dataset.

For data analysis, the programs Excel and GraphPad Prism were used. Statistical analysis and figure generation were done using Python v3.11.12. The figures were refined with Adobe Illustrator (see Supporting Information).

Statistical analysis began with assessment of normality using the Shapiro-Wilk test, followed by assessment of homogeneity of variances using Bartlett’s test, both at a significance level of 0.05. For comparison involving more than two groups, normally distributed data with homogeneous variances were analyzed using ANOVA with Tukey’s post-hoc test. If variances were unequal, Welch’s ANOVA with the Games-Howell post-hoc test was used. Data that did not meet assumptions of normality were analyzed using the Kruskal-Wallis H-test with the pairwise Mann-Whitney U-test. Where multiple comparisons were performed, p-values were adjusted using Holm correction. For comparisons between two groups, either an independent Student’s t-test (with or without Welch’s correction), or a Mann-Whitney U-test was used, depending on data distribution and variance homogeneity. Exact p-values can be obtained from the Supporting Information Tables S2-S4. Significance differences are indicated by asterisks, circles, or diamonds, which correspond to the following values: p < 0.05 (*/°/◇), p < 0.01 (**/°°/◇◇), and p < 0.001 (***/°°°/◇◇◇).

## 3. Results

### 3.1. Monolayer Disruption and Epithelial Integrity

The impact of pressure gradients or O2 concentration on monolayer disruption of FDLE cells was assessed in a Ussing chamber. Accordingly, TEER and Δ*V*_amil_ were measured to determine epithelial integrity and ion channel activity. Exact p-values are available in Supporting Information Tables S2 and S3, and data in the data repository. All electrophysiological measurements were conducted after a 1-hour pressure application at different O2 levels under ALI conditions.

The TEER decreased with higher pressures (Figure 1A) for both O2 levels of 21 % (0 cmH_2_O: [992 ± 107] Ω⋅cm^2^, 4 cmH_2_O: [341 ± 121] Ω⋅cm^2^, 8 cmH_2_O: [272 ± 49] Ω⋅cm^2^, 20 cmH_2_O: [162 ± 24] Ω⋅cm^2^) as well as 60 % O2 (0 cmH_2_O: [738 ± 48] Ω⋅cm^2^, 4 cmH_2_O: [392 ± 44] Ω⋅cm^2^, 8 cmH_2_O: [420 ± 37] Ω⋅cm^2^, 20 cmH_2_O: [219 ± 19] Ω⋅cm^2^). Further, a significant TEER decrease was observed across all applied pressures compared to the control group at 0 cmH_2_O. Notably, FDLE cells treated with 60 % O2 showed a significantly higher TEER at 4, 8, and 20 cmH_2_O compared to 21 % O2 at the respective pressure (Figure 1A). Moreover, a significant decrease in TEER from 4 and 8 cmH_2_O to 20 cmH_2_O was evident at 60 % O2.

**Figure 1.**
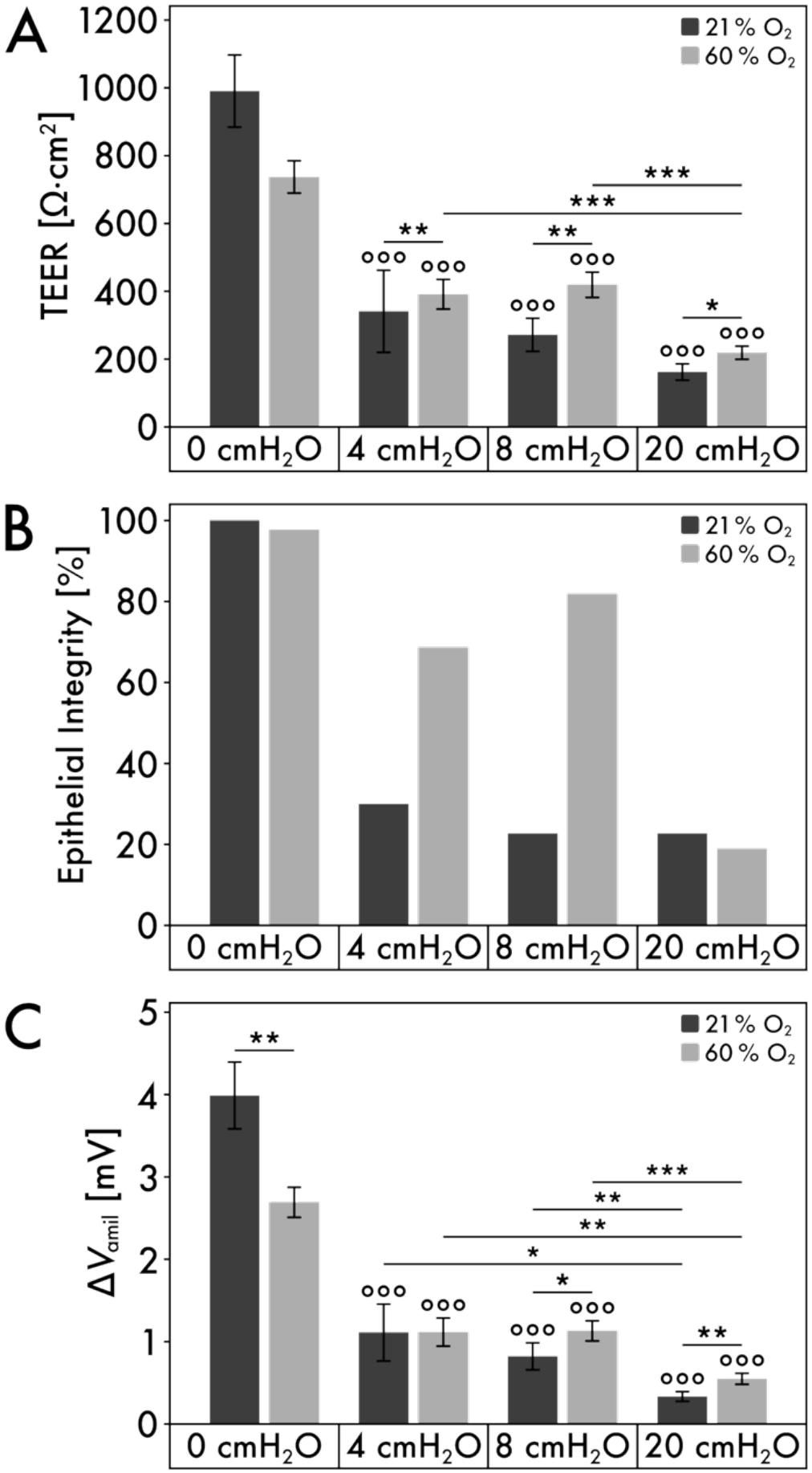
Pressure and O_2_ level strongly affected barrier integrity and Na^+^ transport in FDLE cells. Cells were treated with pressures of 0, 4, 8, and 20 cmH_2_O, respectively, at 21 % O_2_ (dark gray), or 60 % O_2_ (light gray) for 1-hour, followed by Ussing chamber analysis. **A** Transepithelial electrical resistance (TEER). **B** Epithelial integrity. **C** Amiloride-sensitive change in transepithelial potential (Δ*V*_amil_). Bars represent the mean; whiskers indicate the standard error of the mean. Epithelial integrity shows the number of monolayers (in %) with a TEER greater than 250 Ω⋅cm^2^. Statistically significant differences in comparison to the respective control group (0 cmH_2_O) are indicated with circles, while significant differences between groups are marked with asterisks. (°/*: p < 0.05, °°/**: p < 0.01, °°°/***: p < 0.001). Kruskal-Wallis with Mann-Whitney U tests, Holm-corrected.

To assess epithelial integrity in the experimental groups, we assumed a value of 250 Ω⋅cm^2^ for a confluent, intact cell monolayer. The integrity could then be quantified as the percentage of TEER values in the respective group that exceeded this threshold. In accordance with the TEER values, a similar trend was observed for epithelial integrity (Figure 1B). The control group exhibited complete or nearly complete epithelial integrity (0 cmH_2_O at 21 % O2: 100.0 %, and at 60 % O2: 97.7 %). In measurements with 21 % O2, epithelial integrity was uniformly lower than in the control at all pressures, with values ranging from 20 % to 30 % (4 cmH_2_O: 30.0 %, 8 cmH_2_O: 22.7 %, 20 cmH_2_O: 22.7 %). At an O2 level of 60 %, a slightly lower epithelial integrity at 4 and 8 cmH_2_O with 68.6 % and 81.8 % was observed compared with 0 cmH_2_O, whereas 20 cmH_2_O notably reduced integrity to 18.9 %.

The Δ*V*amil, a measure of amiloride-sensitive Na⁺ transport, was equally reduced by pressure application (Figure 1C). Specifically, at an O2 level of 21 %, Δ*V*amil was significantly lower under pressure (4 cmH_2_O: [1.11 ± 0.35] mV, 8 cmH_2_O: [0.82 ± 0.16] mV, 20 cmH_2_O: [0.33 ± 0.06] mV) compared to the control group with [3.99 ± 0.41] mV. Furthermore, the Δ*V*amil at 20 cmH_2_O was also significantly lower than at both 4 and 8 cmH_2_O. At an O2 level of 60%, the Δ*V*amil under pressure (4 cmH_2_O: [1.12 ± 0.17] mV, 8 cmH_2_O: [1.13 ± 0.12] mV, 20 cmH_2_O: [0.55 ± 0.07] mV) was significantly lower than the control (0 cmH_2_O: [2.69 ± 0.18] mV), with a noteworthy decrease from 4 and 8 cmH_2_O to 20 cmH_2_O. When comparing different O2 levels, the groups exposed to 8 and 20 cmH_2_O under 60 % O2 showed significantly higher Δ*V*amil than those at 21 % O2. Notably, the opposite occurred in the control group with Δ*V*amil being lower at 60 % O2 than at 21 % O2. Because monolayers with TEER values below 250 Ω⋅cm^2^ may have paracellular leakages that affect Δ*V*amil measurements, we additionally analyzed Δ*V*amil exclusively in monolayers with a TEER above 250 Ω⋅cm^2^ (Supporting Information Figure S3). This analysis confirmed that ENaC activity is reduced in a pressure-dependent manner, independent of monolayer disruption.

Epithelial integrity was also analyzed by measuring the FITC-dextran concentration in the basolateral compartment after applying pressure to the FDLE cell monolayer (Figure 2). Importantly, FITC-dextran concentration was evaluated after 24 hours, capturing both acute initial disruptions and any long-term alterations. It is important to consider that potential recovery processes may occur during this period, despite the initial disruption. Nevertheless, this method effectively evaluated epithelial integrity and complemented Ussing chamber measurements, thereby confirming monolayer disruption.

**Figure 2.**
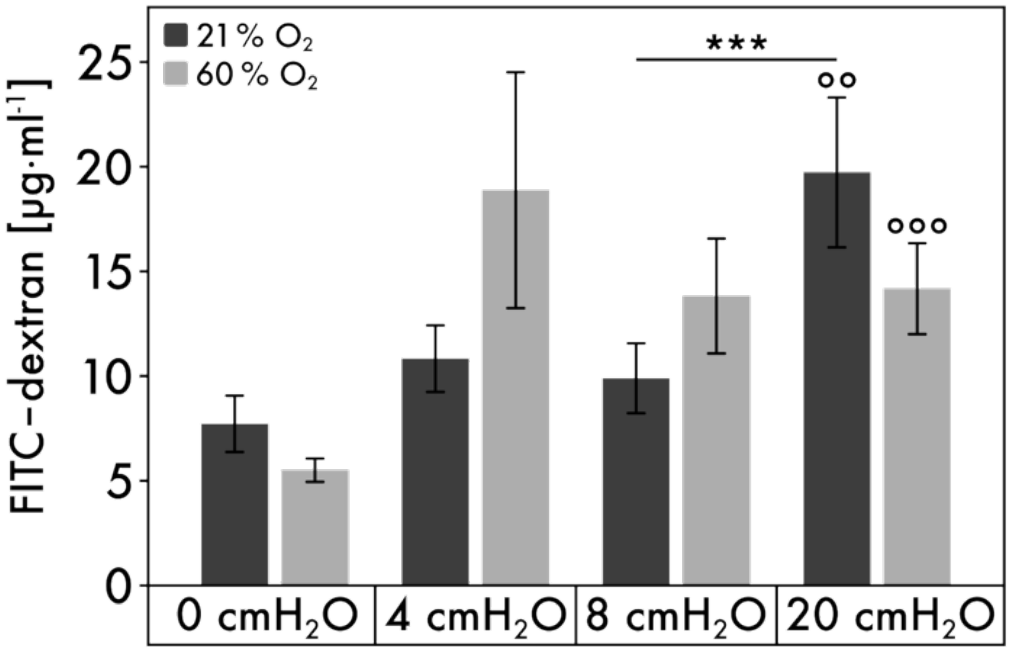
Epithelial integrity of FDLE cells was altered by pressure and O_2_ levels. Transepithelial leakage of FITC-dextran was determined in the basolateral compartment 24 h after pressure application at different O_2_ levels: 21 % (dark gray), and 60 % (light gray) for 1-hour with simultaneous pressure application of 0, 4, 8, and 20 cmH_2_O. Bars represent the mean; whiskers indicate the standard error of the mean. Circles indicate statistically significant differences compared to the control group (0 cmH_2_O); asterisks mark significant differences between the groups. (°/*: p < 0.05, °°/**: p < 0.01, °°°/***: p < 0.001). Kruskal-Wallis with Mann-Whitney U tests, Holm-corrected.

After a pressure application for 1-hour at 21 % O2, we observed consistent FITC-dextran levels at various pressures: 0 cmH_2_O ([7.7 ± 1.3] µg·ml^-1^), 4 cmH_2_O ([10.8 ± 1.6] µg·ml^-1^), and 8 cmH_2_O ([9.9 ± 1.7] µg·ml^-1^). No significant differences were found among these groups. However, at a pressure of 20 cmH_2_O, a higher concentration of FITC-dextran, [19.7 ± 3.6] µg·ml^-1^, was observed, which was significantly higher than in the control group (0 cmH_2_O) and the 8 cmH_2_O group. When we exposed the FDLE cell monolayer to 60 % O2 for 1-hour, there was an increase in FITC-dextran concentrations across all pressure levels: 4 cmH_2_O ([19.8 ± 5.9] µg·ml^-1^), 8 cmH_2_O ([14.5 ± 2.9] µg·ml^-1^), and 20 cmH_2_O ([14.8 ± 2.3] µg·ml^-1^). However, only the 20 cmH_2_O group was significantly higher compared to the 0 cmH_2_O group ([5.8 ± 0.6] µg·ml^-1^). No significant difference was observed between 60 % O2 and 21 % O2

### 3.2. Plasma Membrane Integrity and Disruption

Plasma membrane integrity was analyzed in FDLE cells exposed to various pressure gradients (0, 4, 8, and 20 cmH_2_O) and O2 levels (21 % and 60 %). During pressure application, cells were either subjected to ALI conditions or continuously cultured submerged with medium in the apical compartment (MED), for 1- or 4-hours, respectively. The luminescence signal is reported in arbitrary units (a.u.). Only comparative statistics, not specific values, are presented as noted before (*Plasma Membrane Integrity and Dysfunction*). Luminescence values in arbitrary units are available in the data repository, and exact p-values are provided in Supporting Information Table S4. When interpreting the displayed data, note that plasma membrane integrity increases as luminescence decreases.

Plasma membrane integrity under MED conditions revealed no significant differences between the pressure groups and the control group (0 cmH_2_O) when pressure was applied for 1- or 4-hours, at 21 % O_2_ (Figure 3). However, plasma membrane integrity was significantly lower at 20 cmH_2_O compared to 4 cmH_2_O after 1-hour of pressure. At 4-hours, plasma membrane integrity was significantly higher at 8 cmH_2_O than at 4 cmH_2_O or 20 cmH_2_O. When comparing 1-hour and 4-hour pressure application, significant differences were noted between the 4 cmH_2_O and 20 cmH_2_O groups. Here, the 4-hour groups demonstrated reduced plasma membrane integrity, as indicated by elevated luminescence.

**Figure 3.**
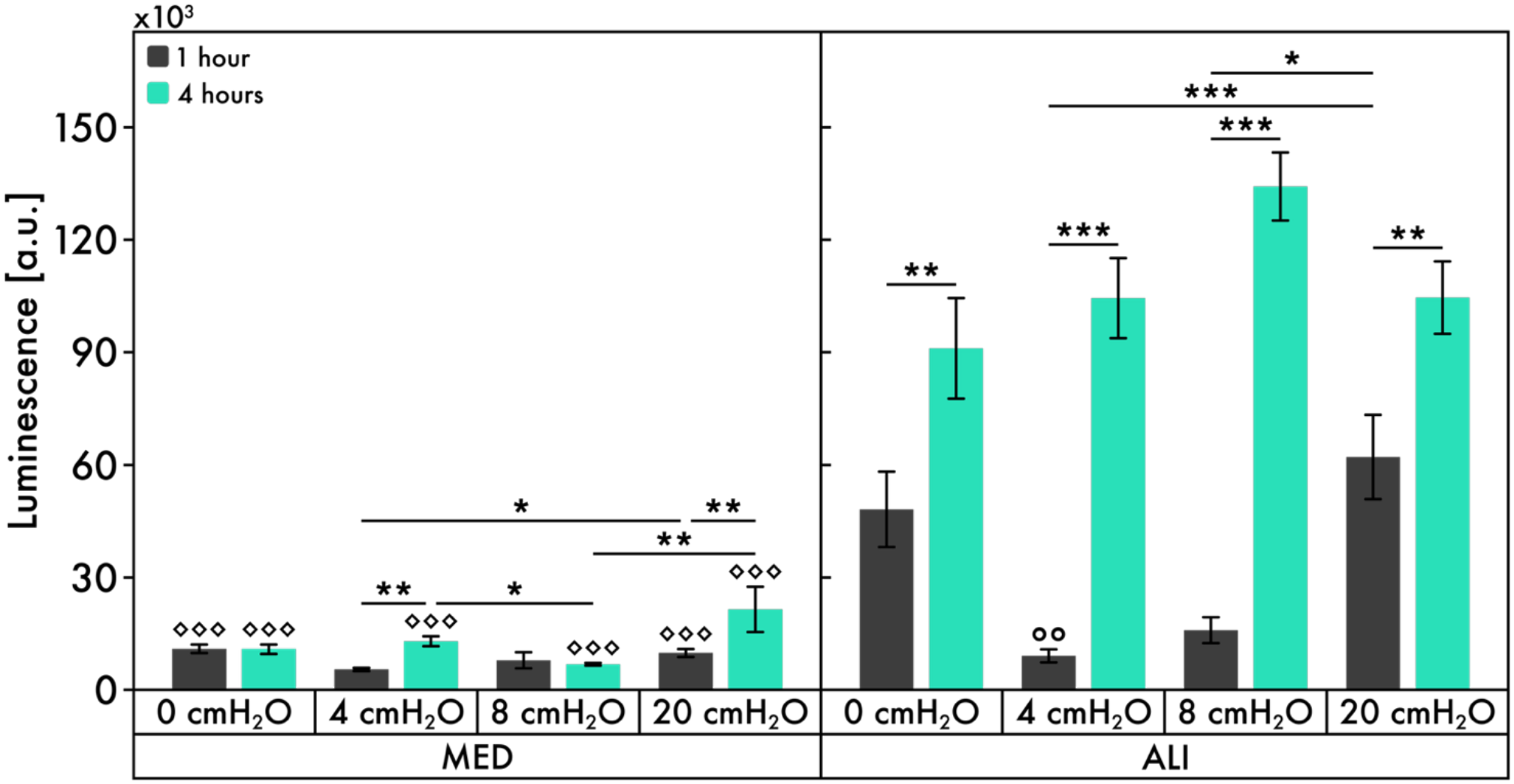
Plasma membrane integrity of FDLE cells was affected by pressure application and duration. Cells were exposed under MED and ALI conditions at 21% O_2_. Pressures of 0, 4, 8 and 20 cmH_2_O were applied for 1-(gray) or 4-(turquoise) hours, respectively. Experiments were conducted immediately after pressure application. Bars show the mean; whiskers indicate the standard error of the mean. Circles represent significances to the control group (0 cmH_2_O); asterisks represent significances between the groups. Diamond symbols show significances between MED groups on the left and to the respective ALI groups on the right (same pressure and application time) (°/*/◇: p < 0.05, °°/**/◇◇: p < 0.01, °°°/***/◇◇◇: p < 0.001). Kruskal-Wallis with Mann-Whitney U tests; Student’s t-test, Holm-corrected.

The ALI groups revealed several trends. Overall, the ALI group exposed to 4-hours of pressure demonstrated significantly higher luminescence signals, indicating lower plasma membrane integrity, compared with their 1-hour counterpart. In the 1-hour ALI group, a significantly higher plasma membrane integrity was observed at 4 cmH_2_O. In contrast, 8 cmH_2_O and 20 cmH_2_O showed no significant differences compared to the control group at 0 cmH_2_O. Moreover, 20 cmH_2_O showed a significantly reduced plasma membrane integrity compared with 4 cmH_2_O and 8 cmH_2_O. In general, the 1-hour pressure exposition showed a tendency toward elevated luminescence signals, indicating reduced plasma membrane integrity with increasing pressure. The 4-hours ALI group showed no differences compared with the control group, suggesting that ALI itself had a greater impact after 4-hours.

Moreover, the MED groups were compared to the corresponding ALI groups. The 4-hour MED group showed significantly higher plasma membrane integrity than the 4-hour ALI group. In addition, significant differences were observed at 0 cmH_2_O and 20 cmH_2_O after 1-hour of pressure, with higher plasma membrane integrity in the MED group than in the ALI group.

Further, plasma membrane integrity was assessed using 60 % O_2_ and 20 cmH_2_O pressure for 4-hours under ALI conditions (Figure 4). No significant difference in plasma membrane integrity was observed between the control groups at 21 % and 60 % O_2_. However, for 20 cmH_2_O, the signal at 60 % O_2_ was significantly lower than that of the 21 % O_2_ group, indicating a higher level of plasma membrane integrity. The 20 cmH_2_O group at 21 % and 60 % O_2_ demonstrated no significant difference compared to 0 cmH_2_O (control).

**Figure 4.**
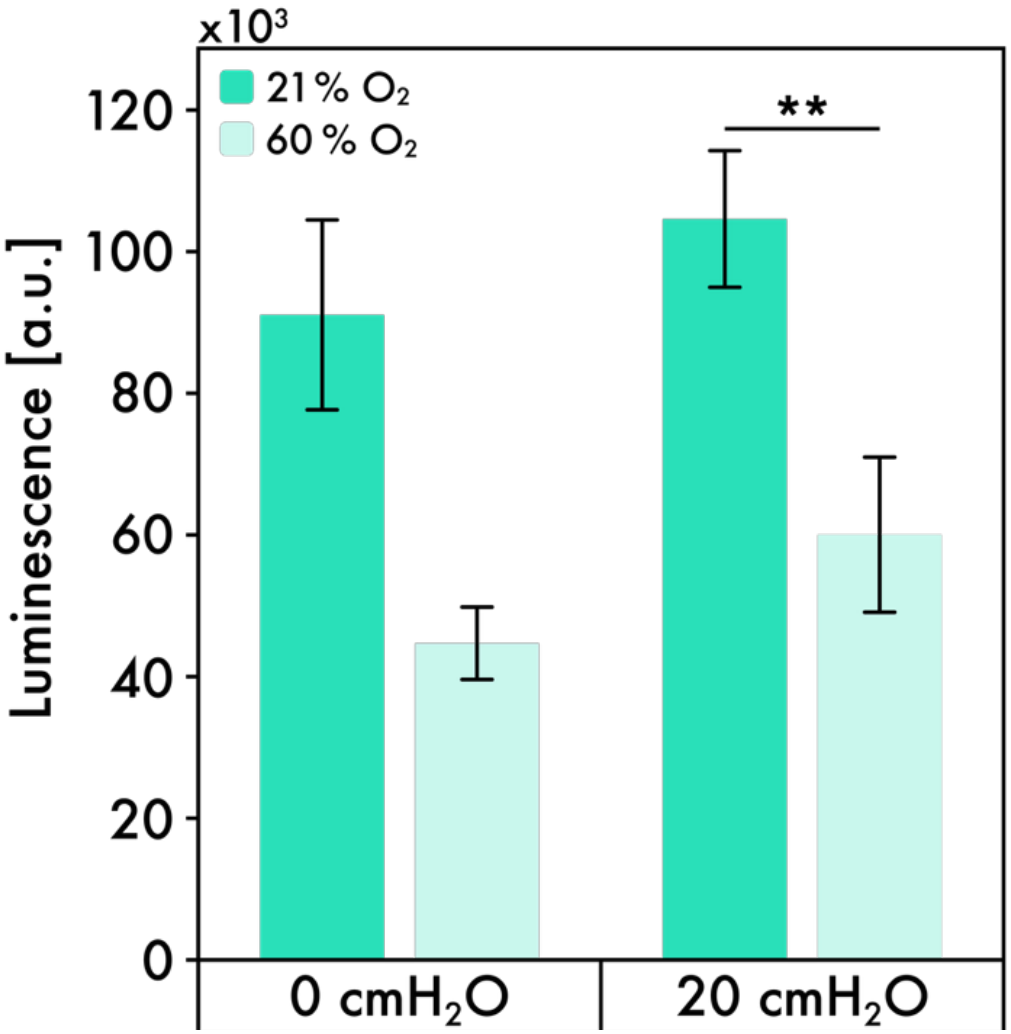
Plasma membrane integrity of FDLE cells after pressure application under different O_2_ levels: dark turquoise – 21 % O_2_, and light turquoise – 60 % O_2_. FDLE cells were exposed under ALI conditions. Pressures of 0 or 20 cmH₂O were applied for 4-hours, respectively. Bars show the mean; whiskers represent the standard error of the mean. Circles represent significance to the control group (0 cmH_2_O), and asterisks represent significance within the group (°/*: p < 0.05, °°/**: p < 0.01, °°°/***: p < 0.001). Kruskal-Wallis with Mann-Whitney U tests, Holm-corrected.

### 3.3. Surfactant Application

Further investigations were conducted to examine the impact of surfactant on FDLE cells under varying O_2_ levels in the presence of a 20 cmH_2_O pressure gradient (Figure 5). Surfactant was introduced under ALI conditions prior to pressure exposure. At 21 % O₂, apical surfactant increased plasma membrane integrity relative to ALI controls after both 1-hour and 4-hour pressure exposure. This increase reached significance after 4 hours but not after 1 hour. At 60 % O₂, surfactant did not provide such benefit. After 4 hours, plasma membrane integrity tended to be lower with surfactant than without, although this difference was not significant. Comparing the surfactant-treated groups directly across oxygen levels, plasma membrane integrity after 4 hours was significantly higher at 21 % O₂ than at 60 % O₂. Thus, the protective effect of surfactant was restricted to normoxic conditions.

**Figure 5.**
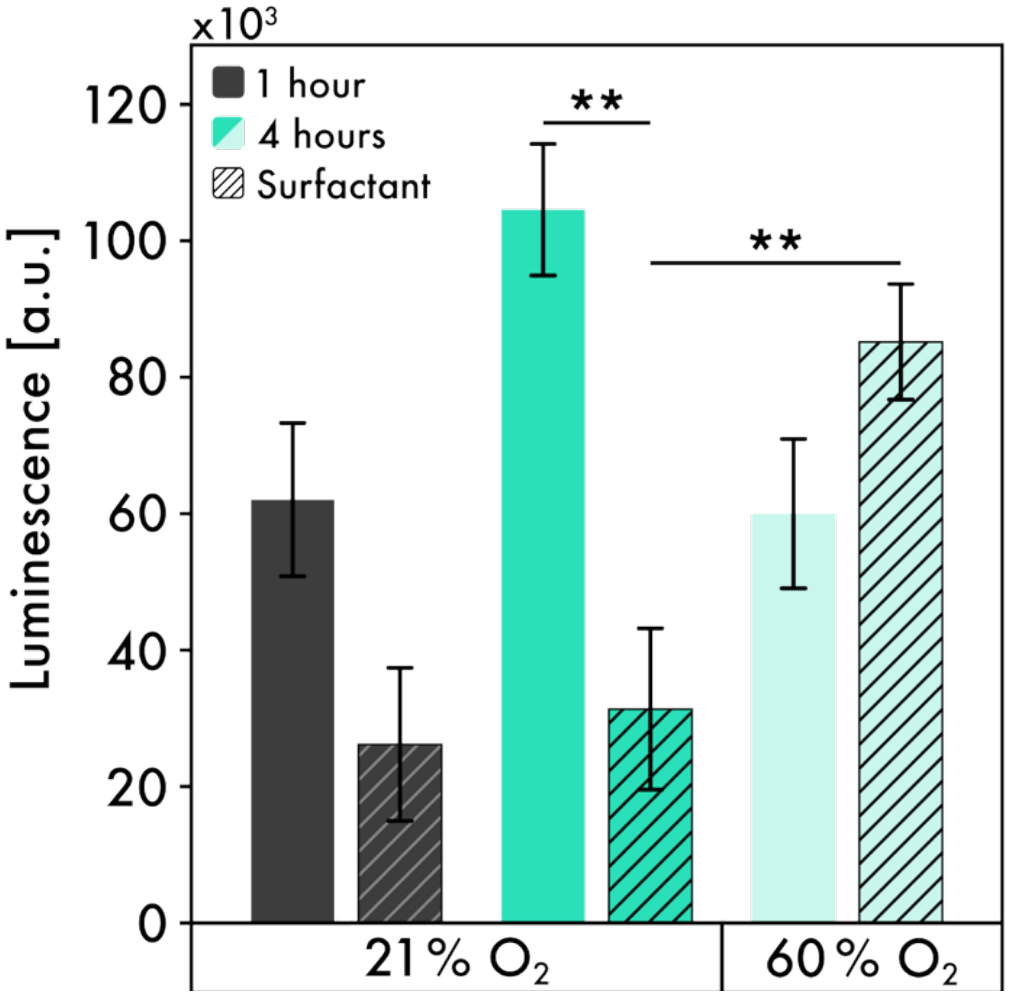
Surfactant improved plasma membrane integrity in pressure-exposed FDLE cells at 21 % O_2_ only. A pressure of 20 cmH_2_O was applied to cells exposed under ALI conditions (plain) or with additional surfactant on the apical side (stripes) for 1-(gray) or 4-(dark/light turquoise) hours at 21 % or 60 % O_2_. Bars show the mean; whiskers represent the standard error of the mean. Significances between groups are marked with asterisks (*: p < 0.05, **: p < 0.01, ***: p < 0.001). Kruskal-Wallis with Mann-Whitney U tests, Holm-corrected.

### 3.4. Recovery Processes

By applying constant pressure gradients to the polarized FDLE cell monolayer and incorporating a recovery phase after pressure application, we sought to investigate potential recovery processes in the monolayer and cells themselves, determining whether pressure-related effects are irreversible or, in fact, reversible.

To this end, we examined monolayer disruption, epithelial integrity, and ion channel activity post-recovery. This was done using Ussing chamber analysis to measure TEER and Δ*V*_amil_ under various pressure gradients and O2 levels (Figure 6). All experiments were conducted under ALI conditions, with pressure application for 1-hour.

**Figure 6.**
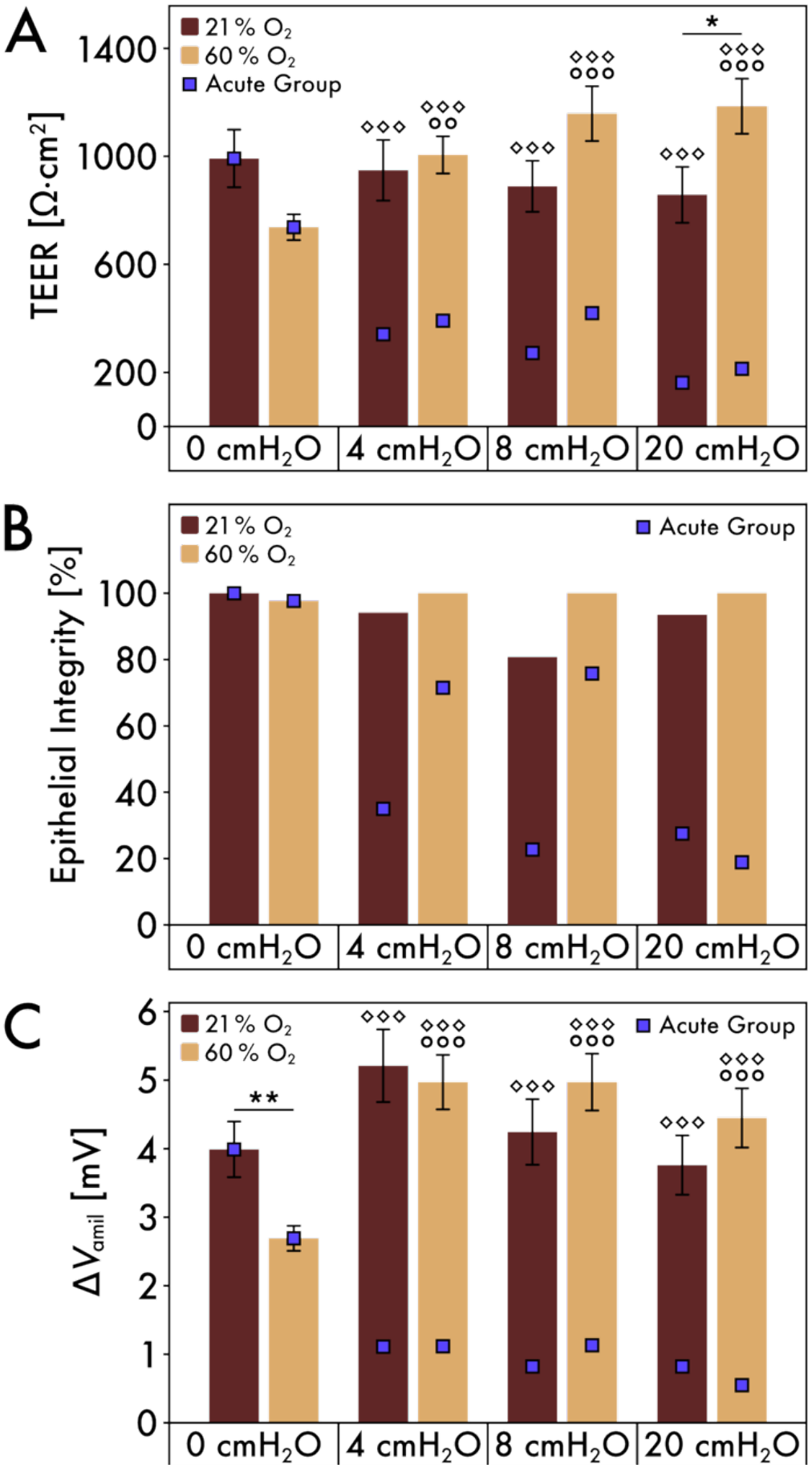
A recovery phase restored barrier integrity and Na^+^ transport in pressure-exposed FDLE cells. Pressures of 0, 4, 8, and 20 cmH_2_O were used at 21 % O_2_ (dark brown), or 60 % O_2_ (light brown), respectively. Ussing chamber measurements were conducted after an additional recovery phase of 24 hours (REC) following 1-hour pressure application. **A** Transepithelial electrical resistance (TEER). **B** Epithelial integrity. **C** Amiloride-sensitive change in transepithelial potential (Δ*V*_amil_). Bars represent the mean; whiskers indicate the standard error of the mean. Epithelial integrity shows an absolute value describing the number of monolayers with a TEER value greater than 250 Ω⋅cm^2^. Significant differences in comparison to the control group (0 cmH_2_O) are indicated with circles; significant differences between groups are marked with asterisks. Diamonds show a significant difference to the acute-response group without REC and blue rectangles represent the mean of the respective acute-response group in Figure 1. °/*/◇: p < 0.05, °°/**/◇◇: p < 0.01, °°°/***/◇◇◇: p < 0.001. Kruskal-Wallis with Mann-Whitney U tests; Student’s t-test, Holm-corrected.

In contrast to the results obtained in the acute-response scheme (Figure 1A), the TEER was significantly higher following REC at both O2 levels (Figure 6A). In detail, after REC, equivalent TEER values were observed in monolayers subjected to different pressure levels (4 cmH_2_O: [948 ± 112] Ω⋅cm^2^, 8 cmH_2_O: [889 ± 94] Ω⋅cm^2^, 20 cmH_2_O: [857 ± 104] Ω⋅cm^2^) and the control at 0 cmH_2_O with [992 ± 107] Ω⋅cm^2^ under 21 % O₂. Moreover, at 60 % O2, the pressure groups even showed a significant increase in TEER (4 cmH_2_O: [1005 ± 69] Ω⋅cm^2^, 8 cmH_2_O: [1158 ± 101] Ω⋅cm^2^, 20 cmH_2_O: [1185 ± 102] Ω⋅cm^2^) compared to the control with [738 ± 48] Ω⋅cm^2^. At both O2 levels, REC groups showed significantly higher TEER compared to the acute-response scheme (Figure 1A). When comparing REC between both O2 levels, a significant difference was noted at 20 cmH_2_O, with the 60 % O2 group demonstrating a higher TEER than the 21 % O2 group.

For epithelial integrity (Figure 6B), a trend in line with the TEER values was observed. Both, the control group and all REC groups achieved complete or nearly complete epithelial integrity (21 % O2; 0 cmH_2_O: 100.0 %, 4 cmH_2_O: 94.1 %, 8 cmH_2_O: 80.8 %, 20 cmH_2_O: 93.5 %; 60 % O2; 0 cmH_2_O: 97.7 %, 4 cmH_2_O: 100.0 %, 8 cmH_2_O: 100.0 %, 20 cmH_2_O: 100.0 %). These results show a higher and reestablished epithelial integrity compared to those groups exposed without REC in the acute-response scheme (Figure 1B).

The Δ*V*_amil_ of the REC groups under 21 % O2 (4 cmH_2_O: [5.21 ± 0.53] mV, 8 cmH_2_O: [4.24 ± 0.48] mV, 20 cmH_2_O: [3.76 ± 0.43] mV) exhibited a marginal increase compared to the control with [3.99 ± 0.41] mV (Figure 6C), yet without statistical significance. However, the REC groups demonstrated a significantly higher Δ*V*_amil_ than the acute-response scheme (Figure 1C). Furthermore, the REC groups under 60 % O2 (4 cmH_2_O: [4.97 ± 0.40] mV, 8 cmH_2_O: [4.97 ± 0.41] mV, 20 cmH_2_O: [4.45 ± 0.43] mV) exhibited a significantly higher Δ*V*_amil_ than the control with [2.69 ± 0.18] mV and the respective acute-response scheme (Figure 1C). Analogous to the acute-response data, Δ*V*_amil_ was further assessed in monolayers with a TEER exceeding 250 Ω⋅cm^2^ to eliminate contributions from paracellular leakage (Supporting Information Figure S4). This analysis confirmed a consistent recovery of ENaC activity across all pressure gradients, with values matching or surpassing those observed in the control group. These findings provide further evidence for the reversibility of pressure-induced effects on ENaC function.

In alignment, plasma membrane integrity of FDLE cells under various pressure gradients (0, 4, 8, and 20 cmH_2_O at ALI only) for 1- and 4-hours under 21 % O_2_, was determined incorporating an additional 24-hour recovery phase. The REC groups exposed to 4-hours of pressure exhibited significantly higher luminescence signals, indicating lower plasma membrane integrity, in comparison to groups exposed for 1-hour (Figure 7). In the 1-hour REC group, only 4 cmH_2_O exhibited a significantly lower luminescence signal than the control at 0 cmH_2_O, i.e., higher plasma membrane integrity. Further, 4 cmH_2_O demonstrated a higher plasma membrane integrity in comparison to 8 and 20 cmH_2_O. In general, the 1-hour group tended to display elevated luminescence signals, indicating reduced plasma membrane integrity, in response to increasing pressures. Overall, plasma membrane integrity of the control group was lower compared to the pressure REC groups.

**Figure 7.**
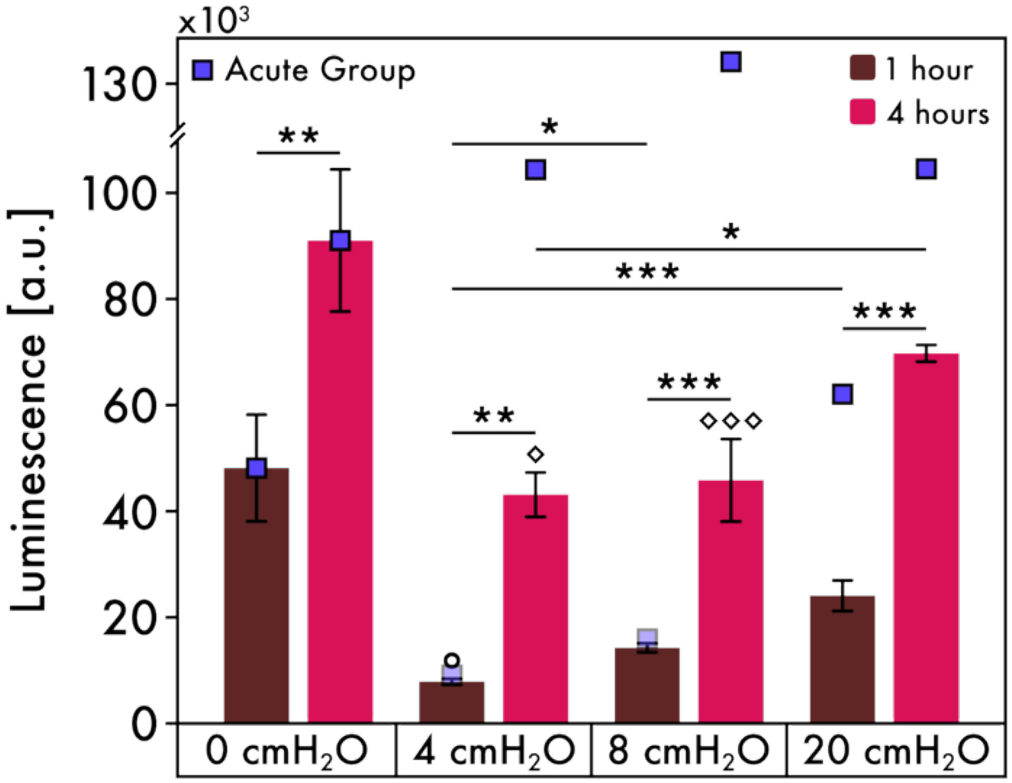
Plasma membrane integrity of pressure-exposed FDLE cells after recovery. Pressures of 0, 4, 8 and 20 cmH_2_O were applied for 1-(brown) or 4-(red) hours under 21 % O_2_. Measurements were conducted after an additional recovery phase of 24 hours (REC) following the pressure application. Bars show the mean and whiskers indicate the standard error of the mean. Circles represent significances to the control group (0 cmH_2_O); asterisks indicate significant differences between the groups. Diamond symbols show significant differences to the respective acute-response group (same pressure and application time) and blue rectangles represent the mean of the respective acute-response group in Figure 3 (°/*/◇: p < 0.05, °°/**/◇◇: p < 0.01, °°°/***/◇◇◇: p < 0.001). Kruskal-Wallis with Mann-Whitney U tests; Welch’s ANOVA with Games-Howell post-hoc, Holm-corrected.

Likewise, the 4-hour groups present similar results. Here, a similar trend of decreasing plasma membrane integrity with rising pressure was evident, as shown by the significant differences between 20 and 4 cmH_2_O. However, the control group does not align with this observation, showing lower plasma membrane integrity than the pressure groups, but with no significant differences. When comparing REC groups to their respective acute-response counterparts without REC (Figure 3), the 1-hour groups showed no significant differences. Nonetheless, a notable trend emerges within the 4-hour groups, which tend to demonstrate higher plasma membrane integrity than the corresponding groups without REC (Figure 3). This discrepancy is most pronounced at 4 and 8 cmH_2_O. At 20 cmH_2_O, no significant difference was found; yet the lower signal in REC compared to the respective acute-response group further supports this trend.

## 4. Discussion

The influence of positive pressure gradients, independent of strain-related mechanical effects, remains unclear. In particular, the mechanisms underlying damage at the epithelial or cellular level, as well as the recovery processes, require further clarification. The implications of these positive pressure gradients on the lung of preterm infants, given their immature state, are of significant clinical interest, particularly compared with the negative pressures that occur during physiological breathing. To address this gap, we systematically investigated the effects of isolated positive pressure gradients on epithelial and plasma membrane integrity under various experimental conditions. The magnitude of the applied pressure significantly influenced epithelial and plasma membrane damage, regardless of the duration of pressure application. Across experiments, higher pressure levels consistently led to greater damage than lower levels. Notably, a clear distinction was observed between 4-8 cmH_2_O and 20 cmH_2_O. Pressures within the 4-8 cmH_2_O range, which simulate milder non-invasive ventilation modes such as CPAP,(21,22) may be associated with milder damage. In contrast, pressures of 20 cmH_2_O, representing more aggressive invasive ventilation,(21) tend to cause more severe injury. This suggests that exceeding a pressure threshold, which may correspond to the shift from non-invasive to invasive ventilation modes, could accelerate tight junction or plasma membrane damage. In contrast, ventilation modes that apply lower pressure levels induce less pronounced damage.

Further, within the range of non-invasive pressure levels, the pressure magnitude seems to have a limited effect on damage, as no significant differences were identified between 4 cmH_2_O and 8 cmH_2_O. Consequently, moderate pressure levels up to 8 cmH_2_O, similar to CPAP, may not necessarily cause greater damage than lower pressures. This led to the hypothesis that, in these lower-pressure regimes, the magnitude of pressure alone does not effectively predict the severity of epithelial injury.

Beyond causing structural epithelial damage, positive pressure gradients also impair ion transport, as evidenced by a decrease in ENaC-mediated Na⁺ transport with increasing pressure. ENaC, together with the basolateral Na,K-ATPase, facilitates transepithelial sodium absorption, which generates the osmotic force required for AFC. This process is paramount for the perinatal transition from a liquid-filled to an air-breathing lung.(33) In preterm infants, this mechanism is compromised because all three ENaC subunits are expressed at lower levels than in term infants, leading to delayed or insufficient AFC and contributing to the pathogenesis of RDS.(34) Prior studies employing Ussing chamber measurements in FDLE cells have already demonstrated pressure-dependent reductions in ENaC activity at hydrostatic pressures as low as 10 cmH₂O, accompanied by decreases in TEER.(8) The present findings confirm and expand upon these observations by demonstrating that ENaC function declines across the clinically relevant pressure range investigated, including pressures typical of both invasive and non-invasive ventilation. It should be noted that the Δ*V*_amil_ analysis presented in Figures 1C and 6C included all measured values, regardless of whether the associated TEER exceeded the 250 Ω⋅cm^2^ threshold for an intact monolayer. This methodological choice was based on epithelial integrity data (Figure 1B), which demonstrated that a substantial proportion of monolayers subjected to pressure exhibited a TEER below this threshold, particularly at 21 % O2.

Excluding these data points would omit a significant portion of the pressure-induced damage spectrum. However, in monolayers with compromised barrier function, Δ*V*_amil_ is markedly attenuated by paracellular shunting, potentially leading to an underestimation of ENaC activity and limiting its reliable interpretation. Nevertheless, no fixed TEER cutoff of 250 Ω⋅cm^2^ was applied, as this threshold was considered inadequate to capture the full spectrum of pressure-induced injury, particularly given the limited understanding of the molecular mechanisms underlying the concurrent impairment of

TEER and Δ*V*_amil_. Notably, several monolayers exhibited TEER values near baseline, indicating substantial loss of epithelial integrity; these measurements reflect the maximum extent of epithelial damage induced by positive pressure. To isolate ENaC-specific effects, Δ*V*_amil_ was also analyzed exclusively from monolayers with a TEER above 250 Ω⋅cm^2^ (Supporting Information Figures S3 and S4). This analysis confirmed a pressure-dependent decline in ENaC activity in acute-response data and a consistent recovery across all pressure gradients, with values reaching or exceeding control levels after the recovery phase. These supplementary findings validate the mechanosensitivity of ENaC to positive pressure and the reversibility of its functional impairment, independent of paracellular leakage. However, restricting this subgroup to monolayers with TEER above 250 Ω·cm² preferentially includes the least injured monolayers. This subgroup analysis should therefore be interpreted as a sensitivity analysis rather than as an unbiased estimate of the overall pressure effect. Both paracellular shunting and this selection bias introduced by the TEER threshold represent limitations of the electrophysiological readout. In the context of a preterm lung that already exhibits baseline deficits in Na⁺ transport and AFC, additional pressure-induced suppression of ENaC activity may further promote alveolar fluid accumulation and compromise gas exchange. Collectively, these findings suggest that positive pressure ventilation may exacerbate the already compromised fluid homeostasis of the immature lung, thereby adding a functional component to the structural epithelial injury.

Factors beyond pressure magnitude, such as oxygen concentration during MV, were found to impact cellular and epithelial outcomes. Hyperoxic exposure was applied exclusively under ALI conditions, as MED conditions impede oxygen diffusion and prevent the observation of oxygen-specific effects. For the assessment of plasma membrane integrity, a 4-hour exposure was selected because 1-hour exposure was insufficient to reveal oxygen-dependent injury, while extended exposures beyond the 4 hours possibly introduce ambiguity in interpreting pressure-specific mechanisms. At the epithelial and cellular level, elevated O_2_ levels also led to impaired barrier function under pressure compared to the control. Notably, 60 % O₂ produced partially beneficial effects that surpassed those of 21 % O₂ under pressure conditions. In contrast, under pressure-free control conditions, elevated oxygen exposure exhibited a trend towards deleterious effects on the epithelium. These results indicate that O2-related effects are closely connected to concurrent mechanical stress from positive pressure within the defined time interval. Previous studies have demonstrated that hyperoxia markedly amplifies VILI under mechanical stress.(35) Moreover, hyperoxic conditions have been shown to promote excessive reactive oxygen species (ROS) generation, which can overwhelm antioxidant defenses and compromise epithelial integrity, particularly in mechanically stressed tissue.(36) The divergence from the present results suggests a time-dependent effect of hyperoxia. Moderate oxygen elevation may induce subinjurious ROS levels that temporarily support cellular metabolic activity or facilitate stress adaptation.(37) Hence, oxidative injury may not be a critical factor during short-term exposure, especially when combined with mechanical stress from positive pressure. Prolonged exposure to positive pressure, accompanied by alterations in epithelial barrier function or membrane stability, may be necessary to increase cellular susceptibility to oxidative injury resulting from elevated oxygen levels.

Application of positive pressure resulted in time-dependent damage at both the monolayer and single-cell levels. Across all pressure levels, this damage was more pronounced following 4-hour exposure compared to 1-hour. Experiments conducted under MED conditions, which simulate fluid-filled lung regions present after birth,(38) showed significantly less damage than those under ALI conditions, which represent the physiological interface during breathing or MV.(39) The reduced damage observed in MED conditions may be attributed to ALI conditions serving as a baseline stressor during the transition from MED to ALI culture. This phenomenon was also evident in ALI preconditioning experiments (see Supporting Information Figure S5), where a 4-hour ALI exposure without pressure application resulted in greater damage than a 1-hour exposure. Moreover, prolonging the ALI preconditioning period did not mitigate ALI-induced damage, suggesting that changes in barrier properties may contribute to this effect, as extended preconditioning times may promote transdifferentiation of AT2 into AT1 cells.(40,41) This shift illustrates a broader limitation of the model’s simplified cellular composition. The FDLE model, although initially predominantly AT2-like, may acquire more AT1-like features during culture and does not reproduce the cellular organization of the intact alveolus. The observed injury and recovery responses therefore reflect functional changes within an immature distal epithelial monolayer rather than complete alveolar injury and regeneration *in vivo*. With respect to the duration of pressure application, MED conditions exhibited a clear deterioration from 1 hour to 4 hours, a trend that likely extends to ALI conditions. Under ALI conditions, additional factors may contribute to the significant differences observed compared to MED conditions. The experiments indicate that the liquid layer above the cells may provide enhanced protection for mechanically vulnerable structures, such as tight junctions, by distributing applied forces more evenly across the epithelial monolayer than at the air-liquid interface. Furthermore, the presence of fluid on both the apical and basolateral sides, rather than only on the basolateral side as in ALI condition, may influence the morphology of individual epithelial cells by affecting cellular volume regulation due to the increased fluid on the apical side.(42,43) A more compact epithelial organization, without lateral spreading or flattening, may enhance protection of tight junctions and individual epithelial cells against externally applied positive pressure. While the presence of fluid appears to protect epithelial cells, this advantage is typically associated with reduced gas exchange, since liquid-filled compartments do not contribute to ventilation during conventional ventilation modes. The improved epithelial outcome observed under MED conditions therefore highlights a trade-off between tissue protection and effective aeration. These findings provide a rationale for exploring alternative ventilation strategies, such as liquid ventilation, in which the lung is intentionally filled with a gas-carrying liquid during MV to maintain gas exchange while potentially preserving epithelial integrity.(44–46)

Delamination effects, as previously described,(47) may also contribute to the observed phenomenon. In this context, residual fluid or fluid droplets at the air–liquid interface can generate heterogeneous surface tension forces. Amplification of these forces by increased positive pressure may result in the detachment of FDLE cells from the porous membrane. This detachment destabilizes the epithelial monolayer, thereby promoting tissue damage and accelerating injury progression induced by positive pressure gradients. Beyond these surface tension effects, the removal of the apical medium leaves no continuous liquid layer covering the cells. In the pressure chamber setup, the supplied gas was humidified, and the flow rate was low, which should have limited water loss. Consequently, we expect possible drying effects to have been minor. Nonetheless, the possibility of local drying of the apical surface during extended exposure cannot be discounted and may have contributed to the injury observed under ALI conditions.

Additionally, buckling effects resulting from deformation of the porous membrane may contribute to the detachment of FDLE cell monolayers.(48) Collectively, these observations indicate that cellular and epithelial damage under ALI conditions cannot be attributed solely to positive pressure effects. Rather, the findings indicate a complex interplay among multiple contributing factors, which appear less pronounced under MED conditions or during shorter ALI exposure times.

Acknowledging the mechanical limitations of the pressure chamber model is important for the interpretation of our findings. *In vivo*, alveolar pressure is intrinsically linked to tissue elastance, geometry, surface tension, and dynamic volume changes. In contrast, our system applies a static positive pressure gradient across a flat, stiff support membrane. This intentionally simplified design was chosen to examine epithelial responses to hydrostatic overpressure while minimizing strain-related effects. The porous insert membrane serves as a support for epithelial polarization and is not intended to model the mechanical properties of the alveolar wall. The implementation of a more compliant membrane would effectively reintroduce the pressure-strain coupling that the model was designed to avoid. However, the model does not reproduce alveolar deformation, dynamic compliance, or surface tension-dependent mechanics. Consequently, the observed effects should be interpreted as epithelial responses to a static pressure gradient, rather than as a full replication of ventilation-induced mechanical forces. The consistent pressure-dependent changes observed across the different functional assays support the conclusion that positive pressure alone can impair epithelial integrity and amiloride-sensitive Na^+^ transport in this model. Future studies will be required to examine these responses in more physiologically complex mechanical environments.

Based upon clinical intervention involving MV, this study investigated the potential of surfactant to modulate pressure-induced cellular responses beyond its established function in reducing surface tension during MV.(49,50) Experiments were conducted to isolate potential cellular effects by applying surfactant during pressure application. Under normoxic conditions, surfactant improved plasma membrane integrity compared to the control group at both 1-hour and 4-hour pressure exposures, whereas under hyperoxic conditions, this effect was reversed, with surfactant-treated cells showing greater plasma membrane damage than the control group. This oxygen-dependent reversal indicates an interaction between oxygen level and surfactant treatment rather than a general protective effect of hyperoxia. Surfactant stabilizes plasma membranes and modulates mechanosensitive responses when oxygen levels remain within the physiological range, thereby reducing pressure-induced cellular stress.(49,50) However, hyperoxic conditions render surfactant lipids and proteins susceptible to oxidative modification,(51) thereby impairing surfactant function and leading to the formation of oxidized lipid species that can promote epithelial injury.(52,53) These oxidative reactions may counteract or reverse the beneficial effects of surfactant on cell membranes under pressure, which may explain the diminished cellular benefit observed at elevated oxygen concentrations.

Due to the multifactorial nature of pressure-induced epithelial injury, the study assessed the capacity of the epithelium to recover from mechanical stress. Following pressure application, recovery occurred over 24 hours, with epithelial and plasma membrane properties partially or fully restored to baseline levels and, in some cases, surpassing control values. Importantly, although the duration of pressure application affected the extent of damage, it did not significantly influence subsequent recovery. This finding indicates that pressure-induced damage within the tested range was largely reversible, suggesting that epithelial impairment may result from functional or structural changes rather than irreversible cell loss. Previous studies have demonstrated that mechanical stimulation activates remodeling mechanisms,(54) suggesting that such stimulation can promote proliferative or reparative responses despite initial injury.(55) The comparison between 0 cmH_2_O and 20 cmH_2_O under ALI conditions, followed by recovery, supports the concept of a dual detrimental and beneficial pressure response, in which pressure induces epithelial injury while also activating repair processes. While the reestablishment of tight junctions likely contributes to barrier restoration,(56) single-cell processes such as cytoskeletal reorganization, increased cell spreading, or directed cell migration may also facilitate resealing of the epithelial monolayer.(57–59) Although epithelial proliferation may contribute to recovery, this outcome is unlikely given the limited proliferative capacity of differentiated FDLE cells. Therefore, any observed proliferative effects are likely dependent on pressure-induced activation of proliferative pathways.(60) The occurrence of such mechanically induced proliferative signaling, as well as its role in supporting functional epithelial regeneration or promoting maladaptive remodeling, remains unresolved.(61,62) Notably, excessive proliferation or the participation of non-epithelial cell types, such as fibroblasts, may contribute to fibrotic or scar-like tissue formation,(63,64) which is particularly concerning during early lung development. At the single-cell level, recovery processes involve repair mechanisms distinct from those observed at the epithelial level. In this context, plasma membrane disruption likely resulted in a rapid influx of Ca²⁺, which subsequently triggered the recruitment and fusion of intracellular vesicles with the plasma membrane.(65) This sequence facilitated patch formation and resealing of the plasma membrane.(65) Furthermore, endosomal sorting complex required for transport (ESCRT) proteins may have been recruited to damage sites, where they mediated the shedding of injured plasma membrane segments, thereby restoring membrane integrity.(66) These processes are closely coordinated with cytoskeletal remodeling and vesicular trafficking, enabling rapid restoration of barrier function following mechanical stress.(67) Collectively, these membrane-autonomous repair mechanisms may contribute significantly to the reversibility of the observed pressure-induced injury. Additionally, increased oxygen levels produced both beneficial and deleterious effects on FDLE cells during pressure exposure. However, the recovery process was independent of oxygen concentration, suggesting that the recovery mechanisms primarily address pressure-induced rather than oxygen-mediated damage. It should be noted that none of these repair mechanisms were directly assessed in the present study. These interpretations are therefore proposed as physiologically plausible explanations for the observed functional restoration, rather than as experimentally demonstrated mechanisms. The same limitation applies to the reduction in Na^+^ transport. The loss of the amiloride-sensitive potential difference provides a quantitative measure of impaired ENaC-mediated transepithelial Na^+^ transport, but it does not reveal whether fewer channels are present at the apical membrane or whether the channels already present are less active. Given that all electrophysiological measurements were performed following a 1-hour pressure exposure, a change in ENaC protein expression is unlikely to fully explain the acute reduction in Δ*V*_amil_. Nevertheless, during the 24-hour recovery phase, a contribution resulting from altered ENaC expression cannot be excluded.

The present study demonstrates that positive pressure gradients induce injury at multiple levels of the fetal distal lung epithelium, thereby compromising both epithelial and cellular integrity. While these effects are not always entirely distinct, the findings indicate that pressure primarily disrupts tight junction organization and diminishes monolayer cohesion. This pattern aligns with mechanically driven destabilization of junctional complexes rather than generalized cytotoxicity. Further, the analysis of epithelial integrity and subcellular injury patterns, including plasma membrane perturbation and the release of intracellular proteases, underscores the complex nature of pressure-induced epithelial damage. Alleviation of mechanical stress facilitated recovery, suggesting that pressure predominantly impairs epithelial organization rather than causing sustained loss of cell viability. This recovery response suggests the activation of epithelial repair mechanisms,(61,63) which may include junctional reassembly, cytoskeletal reorganization, and coordinated collective cell behavior.

Collectively, these findings indicate that positive pressure is a potent and multifaceted modulator of fetal lung epithelial function during MV. Positive pressure induces transient barrier dysfunction, alters ion transport, influences cell mechanics and motility, and activates reparative programs with potential long-term consequences for lung development. These consequences include maladaptive structural remodeling that may predispose the developing lung to persistent architectural changes. By distinguishing the effects of positive pressure from those of volumetric strain, the present study advances classical concepts of VILI and identifies pressure as a significant biomechanical determinant of epithelial dysfunction.

## 5. Conclusion

MV serves as a critical supportive therapy for premature infants with RDS, but it is also linked to adverse outcomes such as BPD. Previous research demonstrated that MV exposes the immature lung to non-physiological deformation compared to tidal breathing.(8) The present study aimed to isolate the effects of MV-associated positive pressure gradients on fetal lung epithelial cell monolayers, specifically separating these effects from volume- and stretch-mediated injury mechanisms.

By limiting the experimental system to FDLE cells cultured as monolayers, the study specifically examined the impact of positive pressure in the absence of complex tissue architecture, alveolar geometry, or cyclic volumetric strain. This approach revealed that positive pressure alone induces a rapid, pressure-dependent loss of epithelial barrier integrity, accompanied by monolayer disruption, reduced amiloride-sensitive Na⁺ transport, and compromised plasma membrane integrity at the single-cell level. These findings identify positive pressure gradients as a direct and independent cause of epithelial injury, distinct from tissue stretch and overdistension.

Despite pronounced acute impairment, epithelial function recovered notably within 24 hours after pressure release, frequently surpassing baseline levels. This observation challenges the notion of a primarily cytotoxic mechanism and instead supports a mechanically induced epithelial injury that is at least partially reversible. Lung epithelial repair is regulated by cellular mechanisms, including tight-junction remodeling, which may actively restore barrier integrity, and the limited proliferative capacity of FDLE cells. Comparable dynamic interactions between injury and reparative capacity have been shown in adult models of VILI involving volutrauma and atelectrauma.(68) At the single-cell level, repair processes differ from those at the epithelial level. Disruptions of the plasma membrane can be restored through the fusion of intracellular vesicles with the membrane, allowing rapid recovery of plasma membrane integrity following mechanical stress.(65)

Limiting this investigation to FDLE cell monolayers defines the boundaries of the study’s conclusion. While the data indicate that positive pressure gradients are a distinct mechanistic factor and a biologically relevant contributor to fetal lung epithelial dysfunction, translating these findings to the intact lung requires consideration of additional physiological variables. These variables include the three-dimensional tissue architecture, cell-matrix interactions, and the dynamic interplay between pressure and volume *in vivo*. Future studies should combine cyclic pressure exposure with volumetric strain to determine how these mechanisms collectively drive remodeling in the developing lung, such as epithelial–mesenchymal transition (EMT) and progression to fibrosis. Moreover, elucidating the signaling pathways underlying pressure-induced cellular alterations will be essential for identifying biomarkers predictive of early-stage epithelial injury and for discovering potential therapeutic targets. Additional investigations into the dynamics of epithelial cells during pressure exposure and recovery, particularly regarding tight-junction disruption, individual cell damage, and EMT-related remodeling,(69) may identify the processes by which monolayer organization is disrupted and potentially restored. Such analyses will require structural and molecular characterization of the monolayers, including the subcellular distribution and expression of ENaC and tight-junction proteins, on culture inserts that permit optical access.

Taken together, these findings suggest that positive pressure gradients serve as a distinct and independent trigger of fetal lung epithelial dysfunction at the cellular level, distinct from volume-mediated stretch injury. The demonstrated capacity for recovery from pressure-induced epithelial injury underscores the need for future mechanistic and translational studies on MV in preterm infants to develop advanced therapies that minimize injury and promote lung regeneration in these vulnerable patients.

## List of Abbreviations

Δ*V*_amil_: amiloride-sensitive change in transepithelial potential
AFC: alveolar fluid clearance
ALI: air-liquid interface
AT1: alveolar type I
AT2: alveolar type II
BPD: bronchopulmonary dysplasia
CPAP: continuous positive airway pressure
EMT: epithelial–mesenchymal transition
ENaC: epithelial sodium channel
ESCRT: endosomal sorting complex required for transport
FBS: fetal bovine serum
FDLE: fetal distal lung epithelial
FiO_2_: fractional inspired oxygen
FITC: fluorescein isothiocyanate
HBSS: Hanks balanced salt solution
MED: apical medium submerged
MEM: minimum essential medium
MV: mechanical ventilation
Na,K-ATPase: sodium-potassium pump
PBS: phosphate buffered saline
RDS: respiratory distress syndrome
REC: recovery
ROS: reactive oxygen species
SpO2: oxygen saturation
TEER: transepithelial electrical resistance
VILI: ventilation-induced lung injury
Vte: transepithelial potential

## Declarations

### Ethics Approval

All experimental protocols were approved by the institutional review board (IRB: Landesdirektion Leipzig, Leipzig, Germany, permit number: TVV15/22). All methods were performed in compliance with Directive 2010/63/EU.

### Consent to Participate

Not applicable

### Clinical Trial Number

Not applicable

### Consent for Publication

Not applicable

### Data Availability Statement

The authors declare that the data supporting the findings of this study are openly available in a public GitHub repository of Jonas Naumann at: https://github.com/naujonas/publication_data.git.

### Author Contributions

Conceptualization: MZ and ML; methodology: ML, MZ, and JN; software: JN; validation: ML, TP, DU, JN, and MZ; formal analysis: TP, ML, DU, and JN; investigation: DU, TP, and JN; resources: ML and MZ; data curation: TP, JN, ML, and DU; writing -original draft: JN; writing -review and editing: MZ, ML, UHT, TP, DU, and JN; visualization: JN; supervision: ML and MZ; project administration: ML and MZ ; funding acquisition: MZ and ML

## Acknowledgement

Jessica Löffler, Anja Barnikol-Oettler, and Bernd Kohlstrunk are greatly acknowledged for technical assistance. We thank Chiesi GmbH (Hamburg, Germany) for providing two free samples of Curosurf 120 mg. The authors thank Chelsie Steele, Kresten Singer, Leah Zeidler, and Kirsten Glaser for fruitful discussions.

## References

1. Walani SR. Global burden of preterm birth. Intl J Gynecology & Obste. 2020 Jul;150(1):31–3. doi:10.1002/ijgo.13195

2. Pickerd N, Kotecha S. Pathophysiology of respiratory distress syndrome. Paediatrics and Child Health. 2009 Apr;19(4):153–7. doi:10.1016/j.paed.2008.12.010

3. De Luca D. Respiratory distress syndrome in preterm neonates in the era of precision medicine: A modern critical care-based approach. Pediatrics & Neonatology. 2021 Feb;62:S3–9. doi:10.1016/j.pedneo.2020.11.005

4. Dini G, Ceccarelli S, Celi F. Strategies for the prevention of bronchopulmonary dysplasia. Front Pediatr. 2024 Jul 24;12:1439265. doi:10.3389/fped.2024.1439265

5. Thébaud B, Goss KN, Laughon M, Whitsett JA, Abman SH, Steinhorn RH, et al. Bronchopulmonary dysplasia. Nat Rev Dis Primers. 2019 Nov 14;5(1):78. doi:10.1038/s41572-019-0127-7

6. Carvalho CG, Silveira RC, Procianoy RS. Ventilator-induced lung injury in preterm infants. Revista Brasileira de Terapia Intensiva. 2013;25(4). doi:10.5935/0103-507X.20130054

7. Regin Y, Gie A, Eerdekens A, Toelen J, Debeer A. Ventilation and respiratory outcome in extremely preterm infants: trends in the new millennium. Eur J Pediatr. 2022 May;181(5):1899– 907. doi:10.1007/s00431-022-04378-y

8. Naumann J, Koppe N, Thome UH, Laube M, Zink M. Mechanical properties of the premature lung: From tissue deformation under load to mechanosensitivity of alveolar cells. Front Bioeng Biotechnol. 2022 Sep 16;10:964318. doi:10.3389/fbioe.2022.964318

9. Sotiropoulos JX, Saugstad OD, Oei JL. Aspects on Oxygenation in Preterm Infants before, Immediately after Birth, and Beyond. Neonatology. 2024 Aug 1;121(5):562–9. doi:10.1159/000540481

10. Martini S, Aceti A, Della Gatta AN, Beghetti I, Marsico C, Pilu G, et al. Antenatal and Postnatal Sequelae of Oxidative Stress in Preterm Infants: A Narrative Review Targeting Pathophysiological Mechanisms. Antioxidants. 2023 Feb 9;12(2):422. doi:10.3390/antiox12020422

11. Desai TJ, Brownfield DG, Krasnow MA. Alveolar progenitor and stem cells in lung development, renewal and cancer. Nature. 2014 Mar;507(7491):190–4. doi:10.1038/nature12930

12. Chakraborty M, Kotecha S. Pulmonary surfactant in newborn infants and children. Breathe. 2013 Dec;9(6):476–88. doi:10.1183/20734735.006513

13. Bove PF, Grubb BR, Okada SF, Ribeiro CMP, Rogers TD, Randell SH, et al. Human Alveolar Type II Cells Secrete and Absorb Liquid in Response to Local Nucleotide Signaling. Journal of Biological Chemistry. 2010 Nov;285(45):34939–49. doi:10.1074/jbc.M110.162933

14. Wang Y, Tang Z, Huang H, Li J, Wang Z, Yu Y, et al. Pulmonary alveolar type I cell population consists of two distinct subtypes that differ in cell fate. Proc Natl Acad Sci USA. 2018 Mar 6;115(10):2407–12. doi:10.1073/pnas.1719474115

15. Brew N, Hooper SB, Zahra V, Wallace M, Harding R. Mechanical Ventilation Injury and Repair in Extremely and Very Preterm Lungs. Morty RE, editor. PLoS ONE. 2013 May 21;8(5):e63905. doi:10.1371/journal.pone.0063905

16. Nabhan AN, Brownfield DG, Harbury PB, Krasnow MA, Desai TJ. Single-cell Wnt signaling niches maintain stemness of alveolar type 2 cells. Science. 2018 Mar 9;359(6380):1118–23. doi:10.1126/science.aam6603

17. Kalikkot Thekkeveedu R, El-Saie A, Prakash V, Katakam L, Shivanna B. Ventilation-Induced Lung Injury (VILI) in Neonates: Evidence-Based Concepts and Lung-Protective Strategies. JCM. 2022 Jan 22;11(3):557. doi:10.3390/jcm11030557

18. Jassal D, Han RNN, Caniggia I, Post M, Tanswell AK. Growth of distal fetal rat lung epithelial cells in a defined serum-free medium. In Vitro Cell Dev Biol -Animal. 1991 Aug;27(8):625–32. doi:10.1007/BF02631105

19. O’Brodovich H, Rafii B, Post M. Bioelectric properties of fetal alveolar epithelial monolayers. American Journal of Physiology-Lung Cellular and Molecular Physiology. 1990 Apr 1;258(4):L201–6. doi:10.1152/ajplung.1990.258.4.L201

20. Jassal D, Han RNN, Caniggia I, Post M, Tanswell AK. Growth of distal fetal rat lung epithelial cells in a defined serum-free medium. In Vitro Cell Dev Biol -Animal. 1991 Aug;27(8):625–32. doi:10.1007/BF02631105

21. Tana M, Tirone C, Aurilia C, Lio A, Paladini A, Fattore S, et al. Respiratory Management of the Preterm Infant: Supporting Evidence-Based Practice at the Bedside. Children. 2023 Mar 10;10(3):535. doi:10.3390/children10030535

22. Roberts CT, Owen LS, Manley BJ, Frøisland DH, Donath SM, Dalziel KM, et al. Nasal High-Flow Therapy for Primary Respiratory Support in Preterm Infants. N Engl J Med. 2016 Sep 22;375(12):1142–51. doi:10.1056/NEJMoa1603694

23. Wyckoff MH, Wyllie J, Aziz K, De Almeida MF, Fabres JW, Fawke J, et al. Neonatal Life Support 2020 International Consensus on Cardiopulmonary Resuscitation and Emergency Cardiovascular Care Science With Treatment Recommendations. Resuscitation. 2020 Nov;156:A156–87. doi:10.1016/j.resuscitation.2020.09.015

24. Ressler B, Lee RT, Randell SH, Drazen JM, Kamm RD. Molecular responses of rat tracheal epithelial cells to transmembrane pressure. American Journal of Physiology-Lung Cellular and Molecular Physiology. 2000 Jun 1;278(6):L1264–72. doi:10.1152/ajplung.2000.278.6.L1264

25. CHIESI USA, Inc. CUROSURF_Market_Leader_Insert.pdf [Internet]. [cited 2026 Mar 24]. Available from: https://resources.chiesiusa.com/Curosurf/CUROSURF_Market_Leader_Insert.pdf

26. Lamboley-Gilmert G, Lacaze-Masmonteil T. The Short-Term Outcome of a Large Cohort of Very Preterm Infants Treated with Poractant Alfa (Curosurf??) for Respiratory Distress Syndrome: A Postmarketing Phase IV Study. Pediatric Drugs. 2003;5(9):639–45. doi:10.2165/00148581-200305090-00006

27. Gesellschaft für Neonatologie und Pädiatrische Intensivmedizin (GNPI), Deutsche Gesellschaft für Kinder- und Jugendmedizin (DGKJ). Surfactanttherapie des Atemnotsyndroms Frühgeborener (RDS) [Internet]. [cited 2026 Mar 24]. Available from: https://gnpi.de/wp-content/uploads/2020/07/024-021l_S2k_Surfactanttherapie_2017-04_01.pdf

28. Williams EE, Gareth Jones J, McCurnin D, Rüdiger M, Nanjundappa M, Greenough A, et al. Functional morphometry: non-invasive estimation of the alveolar surface area in extremely preterm infants. Pediatr Res. 2023 Nov;94(5):1707–13. doi:10.1038/s41390-023-02597-z

29. Dassios T, Dassios KG, Dassios G. Functional morphometry for the estimation of the alveolar surface area in prematurely-born infants. Respiratory Physiology & Neurobiology. 2018 Aug;254:49–54. doi:10.1016/j.resp.2018.04.008

30. Dassios T, Curley A, Morley C, Ross-Russell R. Using Measurements of Shunt and Ventilation-to-Perfusion Ratio to Quantify the Severity of Bronchopulmonary Dysplasia. Neonatology. 2015;107(4):283–8. doi:10.1159/000376567

31. Laube M, Dornis D, Wenzel F, Thome UH. Epidermal growth factor strongly affects epithelial Na+ transport and barrier function in fetal alveolar cells, with minor sex-specific effects. Sci Rep. 2021 Aug 5;11(1):15951. doi:10.1038/s41598-021-95410-y

32. Geys J, Coenegrachts L, Vercammen J, Engelborghs Y, Nemmar A, Nemery B, et al. In vitro study of the pulmonary translocation of nanoparticles. Toxicology Letters. 2006 Jan;160(3):218–26. doi:10.1016/j.toxlet.2005.07.005

33. Jain L, Eaton DC. Physiology of Fetal Lung Fluid Clearance and the Effect of Labor. Seminars in Perinatology. 2006 Feb;30(1):34–43. doi:10.1053/j.semperi.2006.01.006

34. Helve O, Pitkänen OM, Andersson S, O’Brodovich H, Kirjavainen T, Otulakowski G. Low Expression of Human Epithelial Sodium Channel in Airway Epithelium of Preterm Infants With Respiratory Distress. Pediatrics. 2004 May 1;113(5):1267–72. doi:10.1542/peds.113.5.1267

35. Li LF, Liao SK, Ko YS, Lee CH, Quinn DA. Hyperoxia increases ventilator-induced lung injury via mitogen-activated protein kinases: a prospective, controlled animal experiment. Crit Care. 2007;11(1):R25. doi:10.1186/cc5704 PubMed PMID: 17316425; PubMed Central PMCID: PMC2151853.

36. Kallet RH, Matthay MA. Hyperoxic acute lung injury. Respir Care. 2013 Jan;58(1):123–41. doi:10.4187/respcare.01963 PubMed PMID: 23271823; PubMed Central PMCID: PMC3915523.

37. Dickinson BC, Chang CJ. Chemistry and biology of reactive oxygen species in signaling or stress responses. Nat Chem Biol. 2011 Jul 18;7(8):504–11. doi:10.1038/nchembio.607 PubMed PMID: 21769097; PubMed Central PMCID: PMC3390228.

38. Yoon SJ, Han JH, Cho KH, Park J, Lee SM, Park MS. Tools for assessing lung fluid in neonates with respiratory distress. BMC Pediatr. 2022 Dec;22(1):354. doi:10.1186/s12887-022-03361-8

39. Wagner PD. The physiological basis of pulmonary gas exchange: implications for clinical interpretation of arterial blood gases. Eur Respir J. 2015 Jan;45(1):227–43. doi:10.1183/09031936.00039214

40. Bukowy-Bieryłło Z. Long-term differentiating primary human airway epithelial cell cultures: how far are we? Cell Commun Signal. 2021 May 27;19(1):63. doi:10.1186/s12964-021-00740-z PubMed PMID: 34044844; PubMed Central PMCID: PMC8159066.

41. Lacroix G, Koch W, Ritter D, Gutleb AC, Larsen ST, Loret T, et al. Air-Liquid Interface In Vitro Models for Respiratory Toxicology Research: Consensus Workshop and Recommendations. Appl In Vitro Toxicol. 2018 Jun 1;4(2):91–106. doi:10.1089/aivt.2017.0034 PubMed PMID: 32953944; PubMed Central PMCID: PMC7500038.

42. Xie J, Huck WTS, Bao M. Unveiling the Intricate Connection: Cell Volume as a Key Regulator of Mechanotransduction. Annual Review of Biophysics. 2024 Jul 16;53(1):299–317. doi:10.1146/annurev-biophys-030822-035656

43. Chmiel TA, Gardel ML. Confluence and tight junction dependence of volume regulation in epithelial tissue. Weaver VM, editor. MBoC. 2022 Sep 15;33(11):ar98. doi:10.1091/mbc.E22-03-0073

44. Morin C, Simard É, See W, Sage M, Imane R, Nadeau C, et al. Total liquid ventilation in an ovine model of extreme prematurity: a randomized study. Pediatr Res. 2023 Oct 13. doi:10.1038/s41390-023-02841-6

45. Hirschl RB, Pranikoff T, Gauger P, Schreiner RJ, Dechert R, Bartlett RH. Liquid ventilation in adults, children, and full-term neonates. The Lancet. 1995 Nov;346(8984):1201–2. doi:10.1016/S0140-6736(95)92903-7

46. Kaisers U, Kelly KP, Busch T. Liquid ventilation. British Journal of Anaesthesia. 2003 Jul;91(1):143–51. doi:10.1093/bja/aeg147

47. Liu C, Fuller GG. Delamination of epithelia induced by air–liquid interfaces. Discher D, editor. MBoC. 2025 Aug 1;36(8):ar90. doi:10.1091/mbc.E24-11-0500

48. Brown PJ, Green JEF, Binder BJ, Osborne JM. Competing mechanisms for the buckling of an epithelial monolayer identified using multicellular simulation. Mathematical Biosciences. 2025 Feb;380:109367. doi:10.1016/j.mbs.2024.109367

49. Goerke J. Pulmonary surfactant: functions and molecular composition. Biochimica et Biophysica Acta (BBA) -Molecular Basis of Disease. 1998 Nov;1408(2–3):79–89. doi:10.1016/S0925-4439(98)00060-X

50. Ma CCH, Ma S. The role of surfactant in respiratory distress syndrome. Open Respir Med J. 2012;6:44–53. doi:10.2174/1874306401206010044 PubMed PMID: 22859930; PubMed Central PMCID: PMC3409350.

51. Rodríguez-Capote K, Manzanares D, Haines T, Possmayer F. Reactive Oxygen Species Inactivation of Surfactant Involves Structural and Functional Alterations to Surfactant Proteins SP-B and SP-C. Biophysical Journal. 2006 Apr;90(8):2808–21. doi:10.1529/biophysj.105.073106

52. Zheng Y, Sun J, Luo Z, Li Y, Huang Y. Emerging mechanisms of lipid peroxidation in regulated cell death and its physiological implications. Cell Death Dis. 2024 Nov 26;15(11):859. doi:10.1038/s41419-024-07244-x

53. Srivastava N, Wan X. From Damage Signals to Immune Modulators: Oxidized Lipids in Immunometabolic Inflammation. Journal of Lipid Research. 2026 Jan;100990. doi:10.1016/j.jlr.2026.100990

54. Gupta A, Burgess JK, Borghuis T, Slebos D jan, Pouwels SD. Contact-compression induces inflammatory and remodeling responses in bronchial epithelial cells. American Journal of Physiology-Lung Cellular and Molecular Physiology. 2026 Jan 30;ajplung.00247.2025. doi:10.1152/ajplung.00247.2025

55. Li B, Li F, Puskar KM, Wang JHC. Spatial patterning of cell proliferation and differentiation depends on mechanical stress magnitude. Journal of Biomechanics. 2009 Aug;42(11):1622–7. doi:10.1016/j.jbiomech.2009.04.033

56. Shi J, Barakat M, Chen D, Chen L. Bicellular Tight Junctions and Wound Healing. IJMS. 2018 Dec 4;19(12):3862. doi:10.3390/ijms19123862

57. Vlahakis NE, Hubmayr RD. Response of alveolar cells to mechanical stress: Current Opinion in Critical Care. 2003 Feb;9(1):2–8. doi:10.1097/00075198-200302000-00002

58. Galbraith CG, Skalak R, Chien S. Shear stress induces spatial reorganization of the endothelial cell cytoskeleton. Cell Motil Cytoskeleton. 1998;40(4):317–30. doi:10.1002/(SICI)1097-0169(1998)40:4%3C317::AID-CM1%3E3.0.CO;2-8

59. Monemian Esfahani A, Rosenbohm J, Reddy K, Jin X, Bouzid T, Riehl B, et al. Tissue Regeneration from Mechanical Stretching of Cell–Cell Adhesion. Tissue Engineering Part C: Methods. 2019 Nov 1;25(11):631–40. doi:10.1089/ten.tec.2019.0098

60. Sumpio BE, Banes AJ, Levin LG, Johnson G. Mechanical stress stimulates aortic endothelial cells to proliferate. Journal of Vascular Surgery. 1987 Sep;6(3):252–6. doi:10.1016/0741-5214(87)90037-1

61. Wang Y, Wang L, Ma S, Cheng L, Yu G. Repair and regeneration of the alveolar epithelium in lung injury. The FASEB Journal. 2024 Apr 30;38(8):e23612. doi:10.1096/fj.202400088R

62. Zhang Y, Wang Y, Wen C, Wang H, Wang L. Molecular signatures of alveolar type II cell differentiation in acute respiratory distress syndrome. Front Med. 2025 Sep 17;12:1649108. doi:10.3389/fmed.2025.1649108

63. Bi W, Wang R, Hou S, Liu W, Zhang H, Xu Z, et al. Alveolar epithelial type 2 cells in acute lung injury and acute respiratory distress syndrome: spatiotemporal fate and regulation. Burns & Trauma. 2025 Jan 2;13:tkaf050. doi:10.1093/burnst/tkaf050

64. Cabrera-Benítez NE, Parotto M, Post M, Han B, Spieth PM, Cheng WE, et al. Mechanical stress induces lung fibrosis by epithelial–mesenchymal transition*: Critical Care Medicine. 2012 Feb;40(2):510–7. doi:10.1097/CCM.0b013e31822f09d7

65. McNeil PL, Kirchhausen T. An emergency response team for membrane repair. Nat Rev Mol Cell Biol. 2005 Jun;6(6):499–505. doi:10.1038/nrm1665

66. Jimenez AJ, Maiuri P, Lafaurie-Janvore J, Divoux S, Piel M, Perez F. ESCRT Machinery Is Required for Plasma Membrane Repair. Science. 2014 Feb 28;343(6174):1247136. doi:10.1126/science.1247136

67. Andrews NW, Corrotte M. Plasma membrane repair. Current Biology. 2018 Apr;28(8):R392–7. doi:10.1016/j.cub.2017.12.034

68. Bates JHT, Nieman GF, Kollisch-Singule M, Gaver DP. Ventilator-Induced Lung Injury as a Dynamic Balance Between Epithelial Cell Damage and Recovery. Ann Biomed Eng. 2023 May;51(5):1052–62. doi:10.1007/s10439-023-03186-1

69. Gjorevski N, Boghaert E, Nelson CM. Regulation of Epithelial-Mesenchymal Transition by Transmission of Mechanical Stress through Epithelial Tissues. Cancer Microenvironment. 2012 Apr;5(1):29–38. doi:10.1007/s12307-011-0076-5

