## Supplementary Material for "Prematurity, Ventilation, and Recovery: Fetal Lung Epithelial Cell Monolayer Dysfunction Caused by Positive Pressure Gradients"

[*] *Corresponding author*
*Mareike Zink* *zink@physik.uni-leipzig.de*
*Mandy Laube* *Mandy.Laube@medizin.uni-leipzig.de*


#### Materials and Methods

##### Statistics

Python and the following modules were used for statistics and data analysis: numpy, scipy, matplotlib, polars, pingouin [S1-S6]. Microsoft Excel was used as a data base [S7]. Figures were created and revised using Adobe Illustrator [S8].

#### Supporting Tables and Figures

Table S1. Detailed list of sample sizes (n) and descriptive statistics for each experimental group and analysis method. In electrophysiological experiments, care was taken to ensure that data sets compared across experimental groups included, wherever possible, only measurement series from the same rat preparations. This approach aimed to minimize variability associated with individual animals and their specific preparation. However, this was not always achievable for all experimental groups. The limitation was even more pronounced when assessing plasma membrane integrity, as only individual measurement series or specific experimental groups could be evaluated from a single rat preparation.

| Method | Time [h] | $O_2$ level | Condition | Pressure [$cmH_2O$] | Number of Replicates | Unit | Mean | SEM | SD |
|---|---|---|---|---|---|---|---|---|---|
| Ussing Chamber – TEER | 1 | 21 % | ALI | 0 | 24 | $\Omega \cdot cm^2$ | 991.8 | 106.6 | 522.1 |
| | | | | 4 | 20 | $\Omega \cdot cm^2$ | 341.3 | 121.2 | 541.9 |
| | | | | 8 | 22 | $\Omega \cdot cm^2$ | 271.9 | 48.9 | 229.4 |
| | | | | 20 | 22 | $\Omega \cdot cm^2$ | 162.2 | 23.9 | 112.1 |
| | | | ALI + REC | 4 | 34 | $\Omega \cdot cm^2$ | 948.2 | 112.3 | 654.8 |
| | | | | 8 | 26 | $\Omega \cdot cm^2$ | 888.9 | 94.4 | 481.2 |
| | | | | 20 | 31 | $\Omega \cdot cm^2$ | 857.2 | 103.5 | 576.3 |

| | | | | | | | | | |
|---|---|---|---|---|---|---|---|---|---|
| | | 60 % | ALI | 0 | 43 | $\Omega \cdot cm^2$ | 737.8 | 47.8 | 313.2 |
| | | | | 4 | 35 | $\Omega \cdot cm^2$ | 391.5 | 43.8 | 259.1 |
| | | | | 8 | 33 | $\Omega \cdot cm^2$ | 419.5 | 37.3 | 214.3 |
| | | | | 20 | 37 | $\Omega \cdot cm^2$ | 219.1 | 19.4 | 118.2 |
| | | | ALI + REC | 4 | 22 | $\Omega \cdot cm^2$ | 1005.1 | 68.9 | 322.9 |
| | | | | 8 | 23 | $\Omega \cdot cm^2$ | 1157.8 | 101.2 | 485.4 |
| | | | | 20 | 23 | $\Omega \cdot cm^2$ | 1185.4 | 102 | 489 |
| Ussing Chamber – $\Delta V_{amil}$ | 1 | 21 % | ALI | 0 | 24 | mV | 3.99 | 0.41 | 1.99 |
| | | | | 4 | 20 | mV | 1.11 | 0.35 | 1.54 |
| | | | | 8 | 22 | mV | 0.82 | 0.16 | 0.77 |
| | | | | 20 | 22 | mV | 0.33 | 0.06 | 0.28 |
| | | | ALI + REC | 4 | 34 | mV | 5.21 | 0.53 | 3.09 |
| | | | | 8 | 26 | mV | 4.24 | 0.48 | 2.44 |
| | | | | 20 | 31 | mV | 3.76 | 0.43 | 2.4 |
| | | 60 % | ALI | 0 | 43 | mV | 2.69 | 0.18 | 1.2 |
| | | | | 4 | 35 | mV | 1.12 | 0.17 | 1.01 |
| | | | | 8 | 33 | mV | 1.13 | 0.12 | 0.7 |
| | | | | 20 | 37 | mV | 0.55 | 0.07 | 0.4 |
| | | | ALI + REC | 4 | 22 | mV | 4.97 | 0.4 | 1.86 |
| | | | | 8 | 23 | mV | 4.97 | 0.41 | 1.99 |
| | | | | 20 | 23 | mV | 4.45 | 0.43 | 2.07 |
| Plate Reader | 1 | 21 % | MED | 0 | 37 | a.u. | 10916 | 1150 | 6995 |
| | | | | 4 | 6 | a.u. | 5435 | 395 | 968 |
| | | | | 8 | 6 | a.u. | 7857 | 2128 | 5211 |
| | | | | 20 | 12 | a.u. | 9816 | 1067 | 3696 |
| | | | ALI | 0 | 38 | a.u. | 48122 | 10051 | 61957 |
| | | | | 4 | 12 | a.u. | 9089 | 1742 | 6034 |
| | | | | 8 | 12 | a.u. | 15929 | 3451 | 11956 |
| | | | | 20 | 30 | a.u. | 62058 | 11237 | 61545 |
| | | | ALI + REC | 0 | 38 | a.u. | 48122 | 10051 | 61957 |
| | | | | 4 | 6 | a.u. | 7847 | 560 | 1371 |
| | | | | 8 | 6 | a.u. | 14236 | 845 | 2071 |
| | | | | 20 | 18 | a.u. | 24050 | 2883 | 12234 |
| | | | ALI + Surfactant | 20 | 12 | a.u. | 26173 | 11225 | 38885 |
| | 4 | 21 % | MED | 0 | 37 | a.u. | 10916 | 1150 | 6995 |
| | | | | 4 | 6 | a.u. | 12938 | 1309 | 3206 |
| | | | | 8 | 6 | a.u. | 6823 | 338 | 829 |
| | | | | 20 | 7 | a.u. | 21428 | 6024 | 15938 |
| | | | ALI | 0 | 28 | a.u. | 91021 | 13398 | 70898 |
| | | | | 4 | 28 | a.u. | 104410 | 10659 | 56400 |
| | | | | 8 | 31 | a.u. | 134142 | 9062 | 50456 |
| | | | | 20 | 22 | a.u. | 104554 | 9643 | 45229 |
| | | | ALI + REC | 0 | 28 | a.u. | 91021 | 13398 | 70898 |
| | | | | 4 | 6 | a.u. | 43102 | 4180 | 10240 |
| | | | | 8 | 12 | a.u. | 45820 | 7782 | 26958 |

| | | | | | | | | | |
|---|---|---|---|---|---|---|---|---|---|
| | | | | 20 | 6 | a.u. | 69752 | 1577 | 3863 |
| | | | ALI + Surfactant | 20 | 12 | a.u. | 31364 | 11821 | 40948 |
| | | 60 % | ALI | 0 | 12 | a.u. | 44678 | 5112 | 17710 |
| | | | | 20 | 18 | a.u. | 60003 | 10943 | 46429 |
| | | | ALI + Surfactant | 20 | 18 | a.u. | 85189 | 8474 | 35951 |
| FITC-Dextran | 1 | 21 % | ALI | 0 | 17 | $µg·ml^{-1}$ | 7.72 | 1.35 | 5.55 |
| | | | | 4 | 17 | $µg·ml^{-1}$ | 10.83 | 1.59 | 6.56 |
| | | | | 8 | 17 | $µg·ml^{-1}$ | 9.89 | 1.67 | 6.87 |
| | | | | 20 | 18 | $µg·ml^{-1}$ | 19.71 | 3.58 | 15.18 |
| | | 60 % | ALI | 0 | 24 | $µg·ml^{-1}$ | 5.76 | 0.58 | 2.86 |
| | | | | 4 | 22 | $µg·ml^{-1}$ | 19.76 | 5.9 | 27.67 |
| | | | | 8 | 23 | $µg·ml^{-1}$ | 14.47 | 2.87 | 13.78 |
| | | | | 20 | 25 | $µg·ml^{-1}$ | 14.84 | 2.28 | 11.38 |

Table S2. p-values from the statistical significance analysis of the Ussing chamber experiments. Significant p-values are marked in bold.

| Group A – TEER | | | | Group B – TEER | | | | p-value |
|---|---|---|---|---|---|---|---|---|
| Pressure [$cmH_2O$] | Time [h] | $O_2$ Level | Condition | Pressure [$cmH_2O$] | Time [h] | $O_2$ Level | Condition | |
| 0 | 1 | 21 % | ALI | 20 | 1 | 21 % | ALI | **1.02E-07** |
| 0 | 1 | 21 % | ALI | 4 | 1 | 21 % | ALI | **3.18E-05** |
| 0 | 1 | 21 % | ALI | 8 | 1 | 21 % | ALI | **3.97E-06** |
| 20 | 1 | 21 % | ALI | 4 | 1 | 21 % | ALI | 5.58E-01 |
| 20 | 1 | 21 % | ALI | 8 | 1 | 21 % | ALI | 2.80E-01 |
| 4 | 1 | 21 % | ALI | 8 | 1 | 21 % | ALI | 6.23E-01 |
| 0 | 1 | 21 % | ALI | 20 | 1 | 21 % | ALI + REC | 1 |
| 0 | 1 | 21 % | ALI | 4 | 1 | 21 % | ALI + REC | 1 |
| 0 | 1 | 21 % | ALI | 8 | 1 | 21 % | ALI + REC | 1 |
| 20 | 1 | 21 % | ALI + REC | 4 | 1 | 21 % | ALI + REC | 1 |
| 20 | 1 | 21 % | ALI + REC | 8 | 1 | 21 % | ALI + REC | 1 |
| 4 | 1 | 21 % | ALI + REC | 8 | 1 | 21 % | ALI + REC | 1 |
| 4 | 1 | 21 % | ALI | 4 | 1 | 21 % | ALI + REC | **0.000014** |
| 8 | 1 | 21 % | ALI | 8 | 1 | 21 % | ALI + REC | **0.000173** |
| 20 | 1 | 21 % | ALI | 20 | 1 | 21 % | ALI + REC | **4.98E-07** |
| 0 | 1 | 60 % | ALI | 20 | 1 | 60 % | ALI | **1.01E-11** |
| 0 | 1 | 60 % | ALI | 4 | 1 | 60 % | ALI | **5.39E-06** |
| 0 | 1 | 60 % | ALI | 8 | 1 | 60 % | ALI | **2.51E-06** |
| 20 | 1 | 60 % | ALI | 4 | 1 | 60 % | ALI | **4.01E-04** |
| 20 | 1 | 60 % | ALI | 8 | 1 | 60 % | ALI | **1.34E-05** |
| 4 | 1 | 60 % | ALI | 8 | 1 | 60 % | ALI | 2.77E-01 |
| 0 | 1 | 60 % | ALI | 20 | 1 | 60 % | ALI + REC | **0.000489** |
| 0 | 1 | 60 % | ALI | 4 | 1 | 60 % | ALI + REC | **0.002659** |
| 0 | 1 | 60 % | ALI | 8 | 1 | 60 % | ALI + REC | **0.000112** |
| 20 | 1 | 60 % | ALI + REC | 4 | 1 | 60 % | ALI + REC | 0.827112 |

| | | | | | | | | |
|---|---|---|---|---|---|---|---|---|
| 20 | 1 | 60 % | ALI + REC | 8 | 1 | 60 % | ALI + REC | 0.827206 |
| 4 | 1 | 60 % | ALI + REC | 8 | 1 | 60 % | ALI + REC | 0.827206 |
| 4 | 1 | 60 % | ALI | 4 | 1 | 60 % | ALI + REC | **5.03E-08** |
| 8 | 1 | 60 % | ALI | 8 | 1 | 60 % | ALI + REC | **2.36E-09** |
| 20 | 1 | 60 % | ALI | 20 | 1 | 60 % | ALI + REC | **1.79E-10** |
| 0 | 1 | 21 % | ALI | 0 | 1 | 60 % | ALI | 0.112071 |
| 4 | 1 | 21 % | ALI | 4 | 1 | 60 % | ALI | **0.006343** |
| 4 | 1 | 21 % | ALI + REC | 4 | 1 | 60 % | ALI + REC | 0.208258 |
| 8 | 1 | 21 % | ALI | 8 | 1 | 60 % | ALI | **0.005672** |
| 8 | 1 | 21 % | ALI + REC | 8 | 1 | 60 % | ALI + REC | 0.311638 |
| 20 | 1 | 21 % | ALI | 20 | 1 | 60 % | ALI | **0.020772** |
| 20 | 1 | 21 % | ALI + REC | 20 | 1 | 60 % | ALI + REC | **0.015773** |
| Group A – $\Delta V_{\text{amil}}$ | | | | Group B – $\Delta V_{\text{amil}}$ | | | | p-value |
| Pressure [$cmH_2O$] | Time [h] | $O_2$ Level | Condition | Pressure [$cmH_2O$] | Time [h] | $O_2$ Level | Condition | |
| 0 | 1 | 21 % | ALI | 20 | 1 | 21 % | ALI | **5.31E-08** |
| 0 | 1 | 21 % | ALI | 4 | 1 | 21 % | ALI | **1.71E-05** |
| 0 | 1 | 21 % | ALI | 8 | 1 | 21 % | ALI | **6.93E-07** |
| 20 | 1 | 21 % | ALI | 4 | 1 | 21 % | ALI | **1.76E-02** |
| 20 | 1 | 21 % | ALI | 8 | 1 | 21 % | ALI | **5.83E-03** |
| 4 | 1 | 21 % | ALI | 8 | 1 | 21 % | ALI | 9.00E-01 |
| 0 | 1 | 21 % | ALI | 20 | 1 | 21 % | ALI + REC | 1 |
| 0 | 1 | 21 % | ALI | 4 | 1 | 21 % | ALI + REC | 0.76523 |
| 0 | 1 | 21 % | ALI | 8 | 1 | 21 % | ALI + REC | 1 |
| 20 | 1 | 21 % | ALI + REC | 4 | 1 | 21 % | ALI + REC | 0.306752 |
| 20 | 1 | 21 % | ALI + REC | 8 | 1 | 21 % | ALI + REC | 1 |
| 4 | 1 | 21 % | ALI + REC | 8 | 1 | 21 % | ALI + REC | 1 |
| 4 | 1 | 21 % | ALI | 4 | 1 | 21 % | ALI + REC | **0.000001** |
| 8 | 1 | 21 % | ALI | 8 | 1 | 21 % | ALI + REC | **0.000048** |
| 20 | 1 | 21 % | ALI | 20 | 1 | 21 % | ALI + REC | **5.21E-09** |
| 0 | 1 | 60 % | ALI | 20 | 1 | 60 % | ALI | **5.80E-13** |
| 0 | 1 | 60 % | ALI | 4 | 1 | 60 % | ALI | **2.78E-08** |
| 0 | 1 | 60 % | ALI | 8 | 1 | 60 % | ALI | **5.87E-09** |
| 20 | 1 | 60 % | ALI | 4 | 1 | 60 % | ALI | **2.49E-03** |
| 20 | 1 | 60 % | ALI | 8 | 1 | 60 % | ALI | **5.68E-05** |
| 4 | 1 | 60 % | ALI | 8 | 1 | 60 % | ALI | 3.87E-01 |
| 0 | 1 | 60 % | ALI | 20 | 1 | 60 % | ALI + REC | **0.000694** |
| 0 | 1 | 60 % | ALI | 4 | 1 | 60 % | ALI + REC | **0.000006** |
| 0 | 1 | 60 % | ALI | 8 | 1 | 60 % | ALI + REC | **0.000002** |
| 20 | 1 | 60 % | ALI + REC | 4 | 1 | 60 % | ALI + REC | 0.74613 |
| 20 | 1 | 60 % | ALI + REC | 8 | 1 | 60 % | ALI + REC | 0.74613 |
| 4 | 1 | 60 % | ALI + REC | 8 | 1 | 60 % | ALI + REC | 0.838063 |
| 4 | 1 | 60 % | ALI | 4 | 1 | 60 % | ALI + REC | **2.30E-09** |
| 8 | 1 | 60 % | ALI | 8 | 1 | 60 % | ALI + REC | **3.79E-10** |
| 20 | 1 | 60 % | ALI | 20 | 1 | 60 % | ALI + REC | **1.26E-10** |
| 0 | 1 | 21 % | ALI | 0 | 1 | 60 % | ALI | **0.008739** |
| 4 | 1 | 21 % | ALI | 4 | 1 | 60 % | ALI | 0.293749 |

| | | | | | | | | |
|---|---|---|---|---|---|---|---|---|
| 4 | 1 | 21 % | ALI + REC | 4 | 1 | 60 % | ALI + REC | 0.721315 |
| 8 | 1 | 21 % | ALI | 8 | 1 | 60 % | ALI | **0.017328** |
| 8 | 1 | 21 % | ALI + REC | 8 | 1 | 60 % | ALI + REC | 0.688642 |
| 20 | 1 | 21 % | ALI | 20 | 1 | 60 % | ALI | **0.008836** |
| 20 | 1 | 21 % | ALI + REC | 20 | 1 | 60 % | ALI + REC | 0.119485 |

Table S3. p-values from the statistical significance analysis of the FITC-dextran assay. Significant p-values are marked in bold.

| Group A | | | | Group B | | | | p-value |
|---|---|---|---|---|---|---|---|---|
| Pressure [$cmH_2O$] | Time [h] | $O_2$ Level | Condition | Pressure [$cmH_2O$] | Time [h] | $O_2$ Level | Condition | |
| 0 | 1 | 21 % | ALI | 20 | 1 | 21 % | ALI | **0.001592** |
| 0 | 1 | 21 % | ALI | 4 | 1 | 21 % | ALI | 0.116312 |
| 0 | 1 | 21 % | ALI | 8 | 1 | 21 % | ALI | 0.116312 |
| 20 | 1 | 21 % | ALI | 4 | 1 | 21 % | ALI | 0.112704 |
| 20 | 1 | 21 % | ALI | 8 | 1 | 21 % | ALI | **0.007238** |
| 4 | 1 | 21 % | ALI | 8 | 1 | 21 % | ALI | 0.876815 |
| 0 | 1 | 60 % | ALI | 20 | 1 | 60 % | ALI | **0.004346** |
| 0 | 1 | 60 % | ALI | 4 | 1 | 60 % | ALI | 0.052049 |
| 0 | 1 | 60 % | ALI | 8 | 1 | 60 % | ALI | 0.05754 |
| 20 | 1 | 60 % | ALI | 4 | 1 | 60 % | ALI | 1 |
| 20 | 1 | 60 % | ALI | 8 | 1 | 60 % | ALI | 1 |
| 4 | 1 | 60 % | ALI | 8 | 1 | 60 % | ALI | 1 |
| 0 | 1 | 21 % | ALI | 0 | 1 | 60 % | ALI | 0.643279 |
| 4 | 1 | 21 % | ALI | 4 | 1 | 60 % | ALI | 0.787884 |
| 8 | 1 | 21 % | ALI | 8 | 1 | 60 % | ALI | 0.565558 |
| 20 | 1 | 21 % | ALI | 20 | 1 | 60 % | ALI | 0.482915 |

Table S4. p-values from the statistical significance analysis of the plate reader experiments. Significant p-values are marked in bold.

| Group A | | | | Group B | | | | p-value |
|---|---|---|---|---|---|---|---|---|
| Pressure [$cmH_2O$] | Time [h] | $O_2$ Level | Condition | Pressure [$cmH_2O$] | Time [h] | $O_2$ Level | Condition | |
| 0 | 1 | 21 % | MED | 20 | 1 | 21 % | MED | 1 |
| 0 | 1 | 21 % | MED | 4 | 1 | 21 % | MED | 0.098419 |
| 0 | 1 | 21 % | MED | 8 | 1 | 21 % | MED | 0.41167 |
| 20 | 1 | 21 % | MED | 4 | 1 | 21 % | MED | **0.028442** |
| 20 | 1 | 21 % | MED | 8 | 1 | 21 % | MED | 0.638655 |
| 4 | 1 | 21 % | MED | 8 | 1 | 21 % | MED | 1 |
| 0 | 4 | 21 % | MED | 20 | 4 | 21 % | MED | 0.076357 |
| 0 | 4 | 21 % | MED | 4 | 4 | 21 % | MED | 0.310961 |
| 0 | 4 | 21 % | MED | 8 | 4 | 21 % | MED | 0.430035 |
| 20 | 4 | 21 % | MED | 4 | 4 | 21 % | MED | 0.22028 |
| 20 | 4 | 21 % | MED | 8 | 4 | 21 % | MED | **0.006993** |
| 4 | 4 | 21 % | MED | 8 | 4 | 21 % | MED | **0.010823** |

| | | | | | | | | |
|---|---|---|---|---|---|---|---|---|
| 0 | 1 | 21 % | MED | 0 | 4 | 21 % | MED | 1 |
| 4 | 1 | 21 % | MED | 4 | 4 | 21 % | MED | **0.001615** |
| 8 | 1 | 21 % | MED | 8 | 4 | 21 % | MED | 0.393939 |
| 20 | 1 | 21 % | MED | 20 | 4 | 21 % | MED | **0.001191** |
| 0 | 1 | 21 % | ALI | 20 | 1 | 21 % | ALI | 0.206893 |
| 0 | 1 | 21 % | ALI | 4 | 1 | 21 % | ALI | **0.007076** |
| 0 | 1 | 21 % | ALI | 8 | 1 | 21 % | ALI | 0.206893 |
| 20 | 1 | 21 % | ALI | 4 | 1 | 21 % | ALI | **0.000306** |
| 20 | 1 | 21 % | ALI | 8 | 1 | 21 % | ALI | **0.017278** |
| 4 | 1 | 21 % | ALI | 8 | 1 | 21 % | ALI | 0.206893 |
| 0 | 1 | 21 % | ALI + REC | 20 | 1 | 21 % | ALI + REC | 1 |
| 0 | 1 | 21 % | ALI + REC | 4 | 1 | 21 % | ALI + REC | **0.025416** |
| 0 | 1 | 21 % | ALI + REC | 8 | 1 | 21 % | ALI + REC | 1 |
| 20 | 1 | 21 % | ALI + REC | 4 | 1 | 21 % | ALI + REC | **0.000178** |
| 20 | 1 | 21 % | ALI + REC | 8 | 1 | 21 % | ALI + REC | 0.310663 |
| 4 | 1 | 21 % | ALI + REC | 8 | 1 | 21 % | ALI + REC | **0.010823** |
| 0 | 4 | 21 % | ALI | 20 | 4 | 21 % | ALI | 0.758707 |
| 0 | 4 | 21 % | ALI | 4 | 4 | 21 % | ALI | 0.758707 |
| 0 | 4 | 21 % | ALI | 8 | 4 | 21 % | ALI | 0.066028 |
| 20 | 4 | 21 % | ALI | 4 | 4 | 21 % | ALI | 0.758707 |
| 20 | 4 | 21 % | ALI | 8 | 4 | 21 % | ALI | 0.11744 |
| 4 | 4 | 21 % | ALI | 8 | 4 | 21 % | ALI | 0.11744 |
| 0 | 4 | 21 % | ALI + REC | 20 | 4 | 21 % | ALI + REC | 1 |
| 0 | 4 | 21 % | ALI + REC | 4 | 4 | 21 % | ALI + REC | 1 |
| 0 | 4 | 21 % | ALI + REC | 8 | 4 | 21 % | ALI + REC | 0.609225 |
| 20 | 4 | 21 % | ALI + REC | 4 | 4 | 21 % | ALI + REC | **0.012987** |
| 20 | 4 | 21 % | ALI + REC | 8 | 4 | 21 % | ALI + REC | 0.41532 |
| 4 | 4 | 21 % | ALI + REC | 8 | 4 | 21 % | ALI + REC | 1 |
| 0 | 1 | 21 % | ALI + REC | 0 | 4 | 21 % | ALI + REC | **0.002968** |
| 0 | 1 | 21 % | ALI + REC | 0 | 1 | 21 % | ALI | 1 |
| 0 | 4 | 21 % | ALI + REC | 0 | 4 | 21 % | ALI | 1 |
| 0 | 1 | 21 % | ALI | 0 | 4 | 21 % | ALI | **0.002968** |
| 4 | 1 | 21 % | ALI + REC | 4 | 4 | 21 % | ALI + REC | **0.006494** |
| 4 | 1 | 21 % | ALI + REC | 4 | 1 | 21 % | ALI | 0.681965 |
| 4 | 4 | 21 % | ALI + REC | 4 | 4 | 21 % | ALI | **0.025411** |
| 4 | 1 | 21 % | ALI | 4 | 4 | 21 % | ALI | **0.000005** |
| 8 | 1 | 21 % | ALI + REC | 8 | 4 | 21 % | ALI + REC | **0.000646** |
| 8 | 1 | 21 % | ALI + REC | 8 | 1 | 21 % | ALI | 0.384508 |
| 8 | 4 | 21 % | ALI + REC | 8 | 4 | 21 % | ALI | **0.000034** |
| 8 | 1 | 21 % | ALI | 8 | 4 | 21 % | ALI | **0.000003** |
| 20 | 1 | 21 % | ALI + REC | 20 | 4 | 21 % | ALI + REC | **0.000074** |
| 20 | 1 | 21 % | ALI + REC | 20 | 1 | 21 % | ALI | 0.14656 |
| 20 | 4 | 21 % | ALI + REC | 20 | 4 | 21 % | ALI | 0.269111 |
| 20 | 1 | 21 % | ALI | 20 | 4 | 21 % | ALI | **0.004607** |
| 0 | 1 | 21 % | ALI + REC | 0 | 1 | 21 % | MED | **0.000382** |
| 0 | 1 | 21 % | ALI | 0 | 1 | 21 % | MED | **0.000382** |
| 4 | 1 | 21 % | ALI + REC | 4 | 1 | 21 % | MED | **0.025974** |

| | | | | | | | | |
|---|---|---|---|---|---|---|---|---|
| 4 | 1 | 21 % | ALI | 4 | 1 | 21 % | MED | 0.166128 |
| 8 | 1 | 21 % | ALI + REC | 8 | 1 | 21 % | MED | 0.480519 |
| 8 | 1 | 21 % | ALI | 8 | 1 | 21 % | MED | 0.37395 |
| 20 | 1 | 21 % | ALI + REC | 20 | 1 | 21 % | MED | **0.00112** |
| 20 | 1 | 21 % | ALI | 20 | 1 | 21 % | MED | **0.000605** |
| 0 | 4 | 21 % | ALI + REC | 0 | 4 | 21 % | MED | **8.17E-10** |
| 0 | 4 | 21 % | ALI | 0 | 4 | 21 % | MED | **8.17E-10** |
| 4 | 4 | 21 % | ALI + REC | 4 | 4 | 21 % | MED | **1.15E-03** |
| 4 | 4 | 21 % | ALI | 4 | 4 | 21 % | MED | **9.23E-09** |
| 8 | 4 | 21 % | ALI + REC | 8 | 4 | 21 % | MED | **1.05E-03** |
| 8 | 4 | 21 % | ALI | 8 | 4 | 21 % | MED | **2.36E-14** |
| 20 | 4 | 21 % | ALI + REC | 20 | 4 | 21 % | MED | **0.002331** |
| 20 | 4 | 21 % | ALI | 20 | 4 | 21 % | MED | **0.000046** |
| 0 | 4 | 21 % | ALI | 0 | 4 | 60 % | ALI | 0.838862 |
| 0 | 4 | 21 % | ALI | 20 | 4 | 21 % | ALI | 0.838862 |
| 0 | 4 | 60 % | ALI | 20 | 4 | 60 % | ALI | 0.949368 |
| 20 | 4 | 21 % | ALI | 20 | 4 | 60 % | ALI | **0.00478** |
| 20 | 1 | 21 % | ALI | 20 | 1 | 21 % | ALI + Surfactant | 0.080096 |
| 20 | 4 | 21 % | ALI | 20 | 4 | 21 % | ALI + Surfactant | **0.005014** |
| 20 | 4 | 60 % | ALI | 20 | 4 | 60 % | ALI + Surfactant | 0.128564 |
| 20 | 1 | 21 % | ALI + Surfactant | 20 | 4 | 21 % | ALI + Surfactant | 0.743755 |
| 20 | 4 | 21 % | ALI + Surfactant | 20 | 4 | 60 % | ALI + Surfactant | **0.009168** |

### Supporting Information

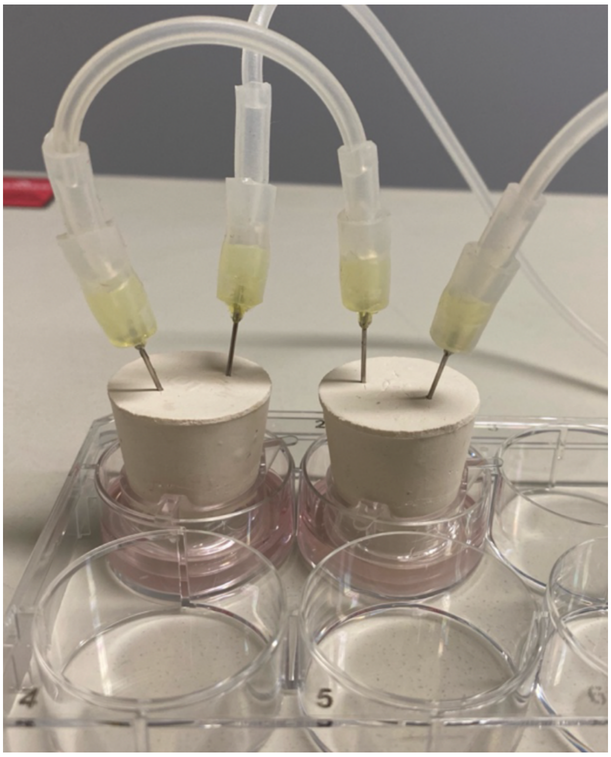


Figure S1. Experimental setup of the pressure chamber.

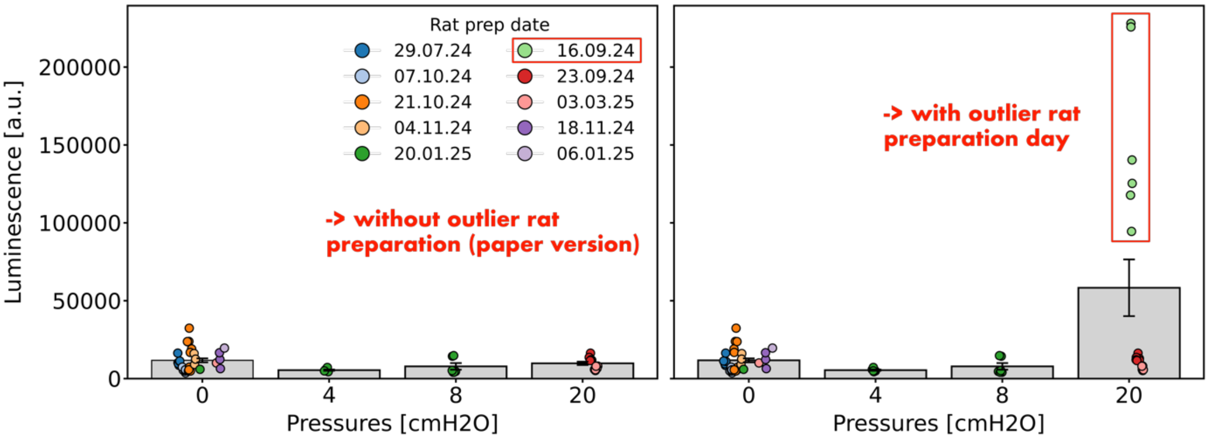


Figure S2. A comparison of luminescence signals from MED 1 h experiments assessing plasma membrane integrity. The graph on the left shows the data without outliers (light green) removed, while the graph on the right presents the original data including outliers (light green). Pressures of 0, 4, 8, and 20 $cmH_2O$ were applied. FDLE cells were used, and experiments were performed at 21 % $O_2$ Plasma membrane integrity was assessed immediately after pressure chamber application. Bars show the mean values, and whiskers indicate the standard error of the mean.

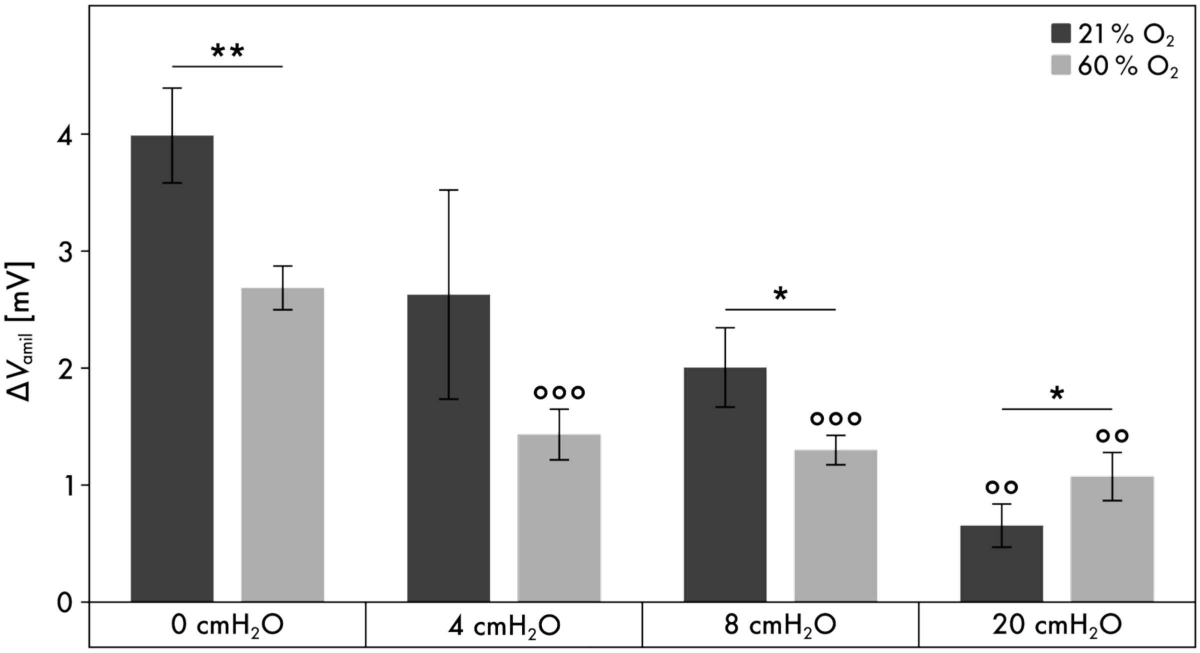


Figure S3. Pressure and $O_2$ level strongly affected $Na^+$ transport in FDLE cells. Cells were exposed to pressures of 0, 4, 8, and 20 $cmH_2O$, respectively, at 21 % $O_2$ (dark gray), or 60 % $O_2$ (light gray) for 1-hour, followed by Ussing chamber analysis. The figure shows the amiloride-sensitive change in transepithelial potential ($\Delta V_{amil}$) in monolayers with a TEER greater than 250 $\Omega \cdot cm^2$. Bars represent the mean; whiskers indicate the standard error of the mean. Significances in comparison to the respective control group (0 $cmH_2O$) are indicated with circles, while significances between groups are marked with asterisks. (°/*: $p < 0.05$, °°/**: $p < 0.01$, °°°/***: $p < 0.001$). Kruskal-Wallis with Mann-Whitney U tests, Holm-corrected.

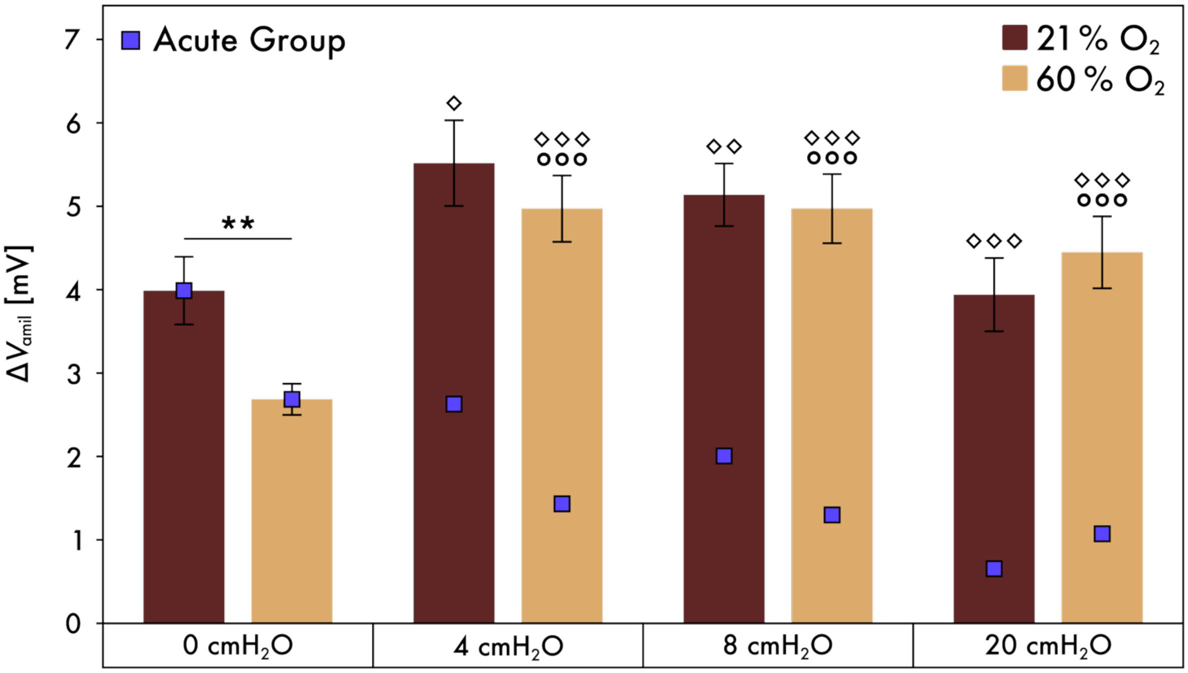


Figure S4. A recovery phase restored barrier integrity and $Na^+$ transport in pressure-exposed FDLE cells. Pressures of 0, 4, 8, and 20 $cmH_2O$ were applied at either 21 % $O_2$ (dark brown), or 60 % $O_2$ (light brown). Ussing chamber measurements were conducted after an additional recovery phase of 24 hours (REC) following 1-hour pressure application. The figure shows the amiloride-sensitive change in transepithelial potential ($\Delta V_{amil}$) in monolayers with a TEER greater than 250 $\Omega \cdot cm^2$. Bars represent the mean; whiskers indicate the standard error of the mean. Significances in comparison to the control group (0 $cmH_2O$) are indicated with circles; significances between groups are marked with asterisks. Diamonds show a significant difference to the acute-response group without REC, and blue rectangles represent the mean of the respective acute-response group in Figure S3. °/*/◇: $p < 0.05$, °°/**/◇◇: $p < 0.01$, °°°/***/◇◇◇: $p < 0.001$. Kruskal-Wallis with Mann-Whitney U tests; Student's t-test, Holm-corrected.

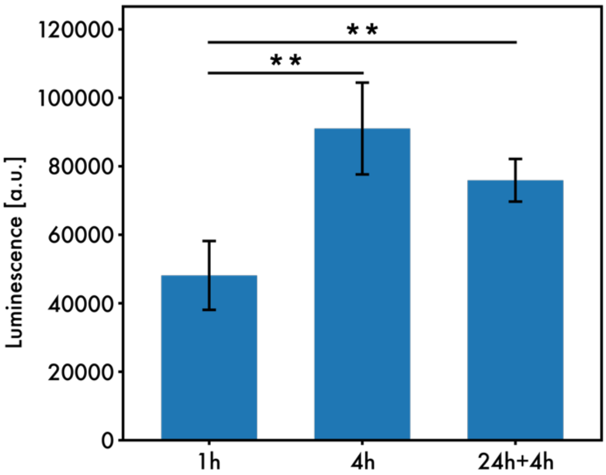


Figure S5. Plasma membrane integrity of the FDLE cells after ALI preconditioning (without pressure). An oxygen level of 21 % $O_2$ was used. Experiments were conducted after the respective preconditioning time. Bars show the mean values, and whiskers indicate the standard error of the mean. Asterisks show the significances (*: $p < 0.05$, **: $p < 0.01$, ***: $p < 0.001$). Kruskal-Wallis with Mann-Whitney U tests, Holm-corrected.

#### References


S1 Rossum, G. van; Drake, F. L. *The Python Language Reference*, Release 3.0.1 [Repr.].; Python documentation manual / Guido van Rossum; Fred L. Drake [ed.]; Python Software Foundation: Hampton, NH, 2010.

S2 Harris, C. R.; Millman, K. J.; van der Walt, S. J.; Gommers, R.; Virtanen, P.; Cournapeau, D.; Wieser, E.; Taylor, J.; Berg, S.; Smith, N. J.; Kern, R.; Picus, M.; Hoyer, S.; van Kerkwijk, M. H.; Brett, M.; Haldane, A.; del Río, J. F.; Wiebe, M.; Peterson, P.; Gérard-Marchant, P.; Sheppard, K.; Reddy, T.; Weckesser, W.; Abbasi, H.; Gohlke, C.; Oliphant, T. E. Array Programming with NumPy. *Nature* **2020**, *585* (7825), 357–362. https://doi.org/10.1038/s41586-020-2649-2.

S3 Virtanen, P.; Gommers, R.; Oliphant, T. E.; Haberland, M.; Reddy, T.; Cournapeau, D.; Burovski, E.; Peterson, P.; Weckesser, W.; Bright, J.; van der Walt, S. J.; Brett, M.; Wilson, J.; Millman, K. J.; Mayorov, N.; Nelson, A. R. J.; Jones, E.; Kern, R.; Larson, E.; Carey, C. J.; Polat, İ.; Feng, Y.; Moore, E. W.; VanderPlas, J.; Laxalde, D.; Perktold, J.; Cimrman, R.; Henriksen, I.; Quintero, E. A.; Harris, C. R.; Archibald, A. M.; Ribeiro, A. H.; Pedregosa, F.; van Mulbregt, P.; SciPy 1.0 Contributors;

Vijaykumar, A.; Bardelli, A. P.; Rothberg, A.; Hilboll, A.; Kloeckner, A.; Scopatz, A.; Lee, A.; Rokem, A.; Woods, C. N.; Fulton, C.; Masson, C.; Häggström, C.; Fitzgerald, C.; Nicholson, D. A.; Hagen, D. R.; Pasechnik, D. V.; Olivetti, E.; Martin, E.; Wieser, E.; Silva, F.; Lenders, F.; Wilhelm, F.; Young, G.; Price, G. A.; Ingold, G.-L.; Allen, G. E.; Lee, G. R.; Audren, H.; Probst, I.; Dietrich, J. P.; Silterra, J.; Webber, J. T.; Slavič, J.; Nothman, J.; Buchner, J.; Kulick, J.; Schönberger, J. L.; de Miranda Cardoso, J. V.; Reimer, J.; Harrington, J.; Rodríguez, J. L. C.; Nunez-Iglesias, J.; Kuczynski, J.; Tritz, K.; Thoma, M.; Newville, M.; Kümmerer, M.; Bolingbroke, M.; Tartre, M.; Pak, M.; Smith, N. J.; Nowaczyk, N.; Shebanov, N.; Pavlyk, O.; Brodtkorb, P. A.; Lee, P.; McGibbon, R. T.; Feldbauer, R.; Lewis, S.; Tygier, S.; Sievert, S.; Vigna, S.; Peterson, S.; More, S.; Pudlik, T.; Oshima, T.; Pingel, T. J.; Robitaille, T. P.; Spura, T.; Jones, T. R.; Cera, T.; Leslie, T.; Zito, T.; Krauss, T.; Upadhyay, U.; Halchenko, Y. O.; Vázquez-Baeza, Y. SciPy 1.0: Fundamental Algorithms for Scientific Computing in Python. *Nat Methods* **2020**, *17* (3), 261–272. https://doi.org/10.1038/s41592-019-0686-2.

S4 The Matplotlib Development Team. Matplotlib: Visualization with Python, 2024. https://doi.org/10.5281/ZENODO.11201097.

S5 Ritchie Vink; Stijn de Gooijer; Alexander Beedie; Marco Edward Gorelli; Orson Peters; Weijie Guo; Gijs Burghoorn; J van Zundert; Gert Hulselmans; Cory Grinstead; Marshall; chielP; Itamar Turner-Trauring; Lawrence Mitchell; Matteo Santamaria; Daniël Heres; Josh Magarick; Karl Genockey; ibENPC; deanm0000; Henry Harbeck; Moritz Wilksch; eitsupi; Ion Koutsouris; Jorge Leitao; Mick van Gelderen; Liam Brannigan; Petros Barbagiannis. Pola-Rs/Polars: Python Polars 1.16.0, 2024. https://doi.org/10.5281/ZENODO.14244124.

S6 Vallat, R. Pingouin: Statistics in Python. *JOSS* **2018**, *3* (31), 1026. https://doi.org/10.21105/joss.01026.

S7 Microsoft Corporation. Microsoft Excel, 2024. https://office.microsoft.com/excel.

S8 Adobe Inc. Adobe Illustrator, 2024. https://adobe.com/products/illustrator.
